# Evaluating the ability of the MULTI-evolve models to benefit from epistatic information

**DOI:** 10.64898/2026.12.15.774141

**Authors:** Vincent Q. Tran, Silvana Konermann, Patrick D. Hsu

## Abstract

MULTI-evolve is an end-to-end framework for the rapid engineering of protein multimutants. One module of this framework is a fully connected neural network (FCNN) that we had claimed enables extrapolation to multimutants by learning epistasis when trained on single and double mutants. Subsequent analysis by Visani et al. (2026) challenged this claim by showing that our FCNN approach performs similarly to an additive baseline, and the FCNN models do not represent or explicitly learn epistasis. We have now reproduced their findings by comparing MULTI-evolve’s FCNN to a ridge regression model. After exploring the performance of these models more deeply, we find that both models benefit from epistatic information in the training data: at fixed training set size, double mutants with greater epistatic content improve multimutant prediction for both the FCNN and Ridge models, even though neither model explicitly learns epistasis. These gains reflect shifts in the models’ single-mutant coefficients, which can arise from bias absorption of average epistatic effects as well as from prediction error variance reduction. Overall, the MULTI-evolve framework’s design principle of training on double mutants is supported and continues to enable extrapolation to multimutants.

## 1. Introduction

We recently published MULTI-evolve, a machine learning-guided end-to-end framework for rapid engineering of target proteins through the design of hyperactive multimutants (Tran et al. 2026). It integrates protein language models (PLMs) for single-mutant nomination, an experimental strategy focused on generating a double mutant dataset, a fully connected neural network (FCNN) for extrapolation to multimutants, and a multisite mutagenesis pipeline for efficient generation of constructs for experimental testing. Visani et al. raised concerns about the interpretation of MULTI-evolve’s multimutant extrapolation component, specifically that the fully connected neural network (FCNN) trained on single and double mutants does not learn epistasis as we claimed (Visani et al. 2026). We have reproduced their central findings and agree with their core empirical conclusions. Here we investigate the FCNN’s behavior in more detail, evaluate alternative models to learn epistasis, and explore the basis for MULTI-evolve’s engineering gains.

While we demonstrated superior performance of our FCNN approach over common baselines for multimutant prediction, we did not compare our FCNN to a linear model. Visani et al. demonstrate that the predictions from our FCNN are strongly correlated with a simple ridge regression additive model for the three proteins we engineered. Additionally, they claim the following: 1) An increase in model performance from training on double mutants is primarily driven by prediction error variance reduction, 2) neither the FCNN nor Ridge models represent or learn epistasis, 3) our deep mutational scanning (DMS) data benchmark at high N regimes does not show that an FCNN model ever performs better than a linear regression model, and 4) additive models capture a fraction of pairwise epistatic signal through bias terms, which Visani et al. refer to as a misspecification bias (Visani et al. 2026).

Our new analyses confirm that the FCNN does not learn epistasis, or more specifically, it does not learn each unique epistatic interaction. However, both models benefit from the epistatic content of the training data, which occurs through model coefficient shifts originating from the absorption of mean epistatic effects as well as prediction error variance reduction. The epistatic information captured by the double mutant data generation strategy improves multimutant extrapolation for both models. Overall, the MULTI-evolve framework’s design principle of training on doubles is supported, and by using compact training sets with double mutants, MULTI-evolve enables rapid extrapolation and design of complex multimutants.

## 2. Results

### 2.1. FCNN and Ridge models do not learn epistasis but both benefit from epistatic information in the training data

As noted by Visani et al. (see their Fig. 1,3), we confirmed that predictions by MULTI-evolve’s FCNN and a linear regression model (ridge regression) are strongly correlated (Fig. S1) (Visani et al. 2026). Across the three proteins we engineered, multimutant fitness predictions are strongly correlated between the models (Spearman’s *ρ* >0.97). In light of this, our interpretation that our model “learns epistasis” was inaccurate.

**Fig. 1.**
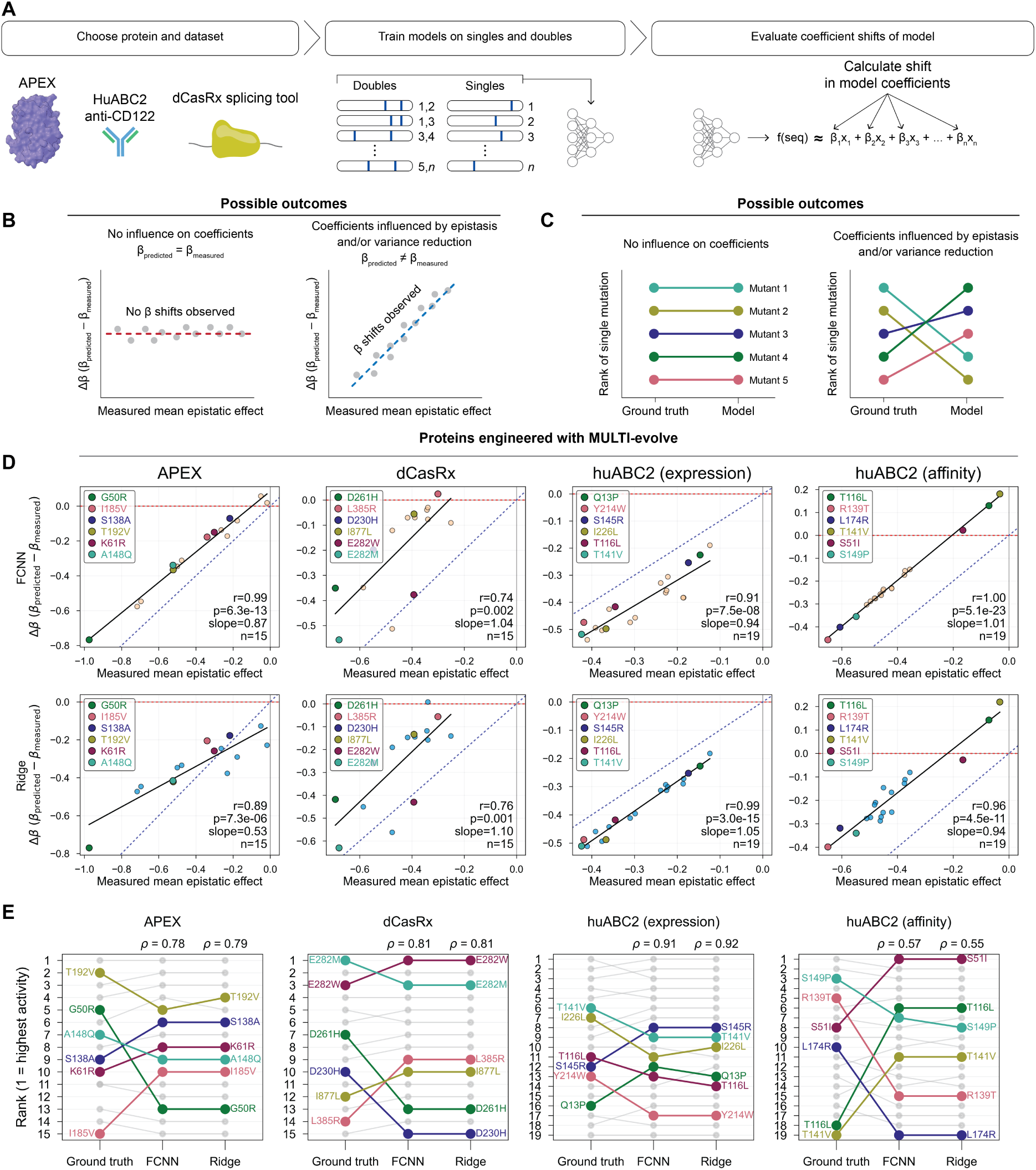
Coefficient shifts in models used in MULTI-evolve track the mean epistatic effect per mutation. (A) Workflow for evaluating how model coefficient shifts relate to the mean epistatic effect per mutation, applied to three proteins engineered with MULTI-evolve – APEX, dCasRx, and an anti-CD122 antibody. Models used one-hot sequence encodings. (B) and (C) are examples to show possible outcomes. (B) For each single mutant, the shift in its model-inferred coefficient (Δ*β* = *β*_predicted_ – *β*_measured_) is plotted against its measured mean epistatic effect, defined as the mean epistasis residual across all double mutants containing that single. (C) Single-mutant rankings by measured activity (ground truth) and by predicted activity from the fully connected neural network (FCNN) and the ridge regression (Ridge) models. If epistasis or variance reduction does not influence the models, then the single mutant rankings should remain unchanged. (D) As in (B), but using datasets from proteins engineered with MULTI-evolve. The black line is an ordinary least-squares fit; the inset reports the Pearson correlation r, the p-value of the Pearson correlation, the slope of the regression line, and the number of single mutants n. The red dotted line indicates the expectation if neither epistasis nor variance reduction affects *β*. If the slope of the regression line aligns with the slope of the “y=x” blue dotted line, then epistasis or variance reduction influences *β*. Colored markers indicate the variants whose rank changes most between single mutant ground truth and model prediction in (E). (E) As in (C), but using datasets from proteins engineered with MULTI-evolve. Spearman correlations *ρ* inset. The six variants whose rank shifts most between single mutant ground truth and either model are colored.

However, we reasoned that these models may still benefit from the epistatic information inherently present in training data that includes double mutants. Although a linear model is additive mathematically (i.e. y = *β*_1_x_1_ + *β*_2_x_2_ + … + *β*_n_x_n_, where *β*_n_ represents the coefficient for each unique single mutation), Visani et al.’s own Appendix C shows that this model fit on singles and doubles produces model-inferred single mutant coefficients biased by averages of the true pairwise effects, which they describe as the misspecification bias (Visani et al. 2026). We hypothesized that this bias absorption into the coefficients uses epistatic information from the double mutant training data, and we set out to characterize its consequences on the model predictions. Using our datasets for APEX, dCasRx, and anti-CD122 antibody (huABC2), we trained both Ridge and our FCNN models on the single and double mutants and measured the mean epistatic effect per mutation, which varied from 0 to −1 (Fig. 1A) (Tran et al. 2026). To assess whether each model absorbs this signal, we plotted the shift in the model-inferred coefficient (Δ*β* = *β*_predicted_ – *β*_measured_, where *β*_predicted_ is the model-predicted single mutant activity and *β*_measured_ is the measured single mutant activity) against the measured mean epistatic effect for each single mutant (Fig. 1B,D). For each single mutation *i*, we define its mean epistatic effect as the average epistasis residual across all double mutants containing mutation *i* (see Methods). Pearson correlations between Δ*β* and the mean epistatic effect ranged from 0.74 to 1.00 for the FCNN (n = 15-19), which was closely matched by the Ridge model across all four datasets. The strong correlations illustrate the expected form of coefficient-level bias absorption, where the coefficient shifts track the measured mean epistatic effects. For example, a mutation that participates in many antagonistic interactions has its coefficient penalized, while one with many synergistic interactions has its coefficient inflated. However, these coefficient shifts can arise from both bias absorption of average epistatic effects and prediction error variance reduction, in which observing each mutation in multiple double mutants averages out measurement noise in its single-mutant activity (Visani et al. 2026). If the protein’s landscape were purely additive, the coefficient shifts would reflect only this correction for measurement noise: error in a single-mutant measurement is shared across every double mutant containing that mutation, so it mimics a mean epistatic effect for that mutation. Where genuine epistasis is present, the shifts would also absorb true average epistatic effects. Each coefficient is fit across all double mutants containing that mutation, so pair-specific interactions average out as the number of partners grows, leaving the mutation’s mean epistatic effect (Visani et al. 2026; Otwinowski and Plotkin 2014). Since epistasis and measurement noise differ across proteins and assays, these shifts will typically combine variance reduction and bias absorption, with the balance between them depending on the system. Overall, training on double mutants moves each mutation’s inferred effect away from its single-mutant measurement alone, which can change which mutations a model prioritizes.

To illustrate the consequence of these coefficient shifts, we ranked single mutants by their measured activity (ground truth) versus their model-predicted activities and compared the orders (Fig. 1C,E). Both models produce single-mutant orderings that differ substantially from the ground truth ranking, with the largest shifts for huABC2 affinity (*ρ* = 0.57 for FCNN, 0.55 for Ridge) (Fig. 1E). As with the coefficient shifts, these ranking changes can reflect bias absorption as well as prediction error variance reduction, with relative contributions that likely depend on the protein and the level of assay measurement noise (Visani et al. 2026). For a protein with no epistasis, the shifts would reflect only variance reduction; as the magnitude of epistasis increases relative to assay noise, the contribution of bias absorption would increase. Bias absorption of this kind is consistent with the misspecification bias mechanism documented in the literature and derived in Visani et al.’s Appendix C (Visani et al. 2026; Otwinowski and Plotkin 2014; Park et al. 2024). We note that the mean epistatic effect is negative for the majority of single mutants in these datasets (Fig. 1D), a pattern consistent with diminishing-returns epistasis arising from a global nonlinearity in the genotype-phenotype map rather than from specific pairwise interactions (Otwinowski and Plotkin 2014; Park et al. 2024). To the extent that mean epistatic effects are absorbed, they may partly reflect compensation for such a nonlinearity.

To further evaluate if the amount of epistatic information in the training data influences the behavior of the FCNN or the Ridge models, we divided DMS datasets into bins of varying proportions of high- and low-epistasis double mutants as determined by the absolute epistasis residual (Fig. 2A; see Methods) (Notin et al. 2023; Li et al. 2023; Engelhart et al. 2022). To control for the correlation between epistasis magnitude and single-mutant effect size, we used stratified sampling to match the distribution of |y_i_| + |y_j_| across bins while maintaining equal training set sizes (see Methods; Supplementary Table 1). These constraints restricted us to a subset of the DMS datasets used in our original benchmarking. For GFP proteins, we selected avGFP as the representative of the protein class because the other GFP orthologs displayed very low levels of epistasis that would make this analysis uninformative (Fig. S2).

**Fig. 2.**
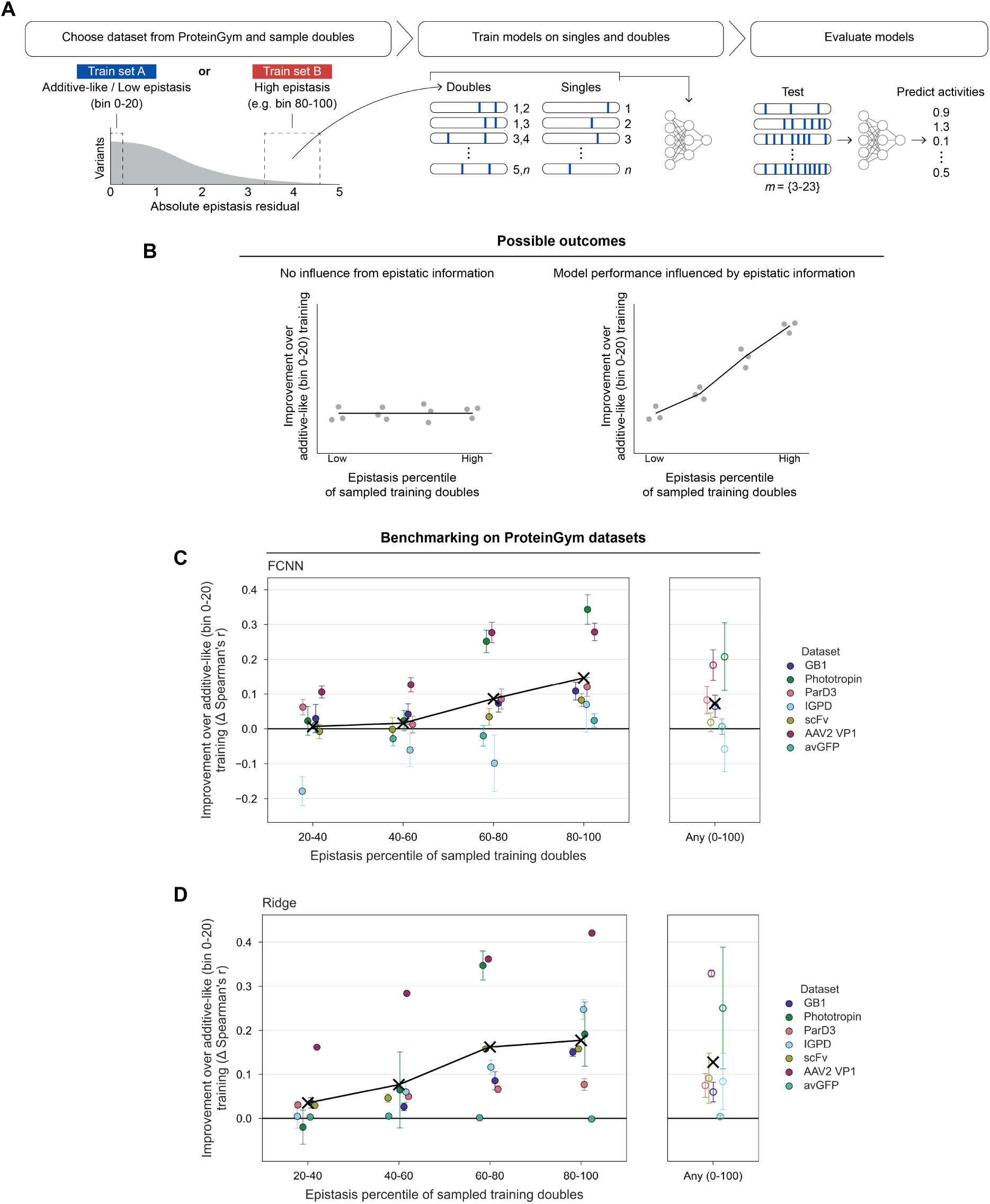
Evaluating the effect of epistatic information on models for multimutant extrapolation. (A) Workflow for evaluating multimutant activity prediction. Models were trained on all single mutants plus double mutants stratified-sampled from bins of increasing epistasis (absolute epistasis residual). Doubles from the lowest bin (0–20 percentile) are referred to as additive-like. Models used one-hot sequence encodings. (B) Plots representing possible outcomes. Improvement in multimutant activity prediction for the FCNN and the Ridge models, computed as the difference in Spearman’s *ρ* between training on doubles from a given epistasis percentile versus training on additive-like (lowest 20%) doubles. If epistasis influences model performance, then model performance should increase with more epistatic content in the training data. (C-D) As in (B), but using ProteinGym benchmark datasets. Each dot represents the average±std of 9 replicate pairings.

We evaluated models trained on these sets of double mutants and their corresponding single mutants for multimutant extrapolation (Fig. 2A-B). In order to determine the influence of increasing epistatic content on model performance, we compared the Spearman correlations between models trained on the lowest epistasis bin (additive-like or low epistasis) versus higher-epistasis bins, and we report the difference in Spearman correlation for our FCNN (Fig. 2C) and the Ridge model (Fig. 2D). For both models, training on doubles with higher epistatic content (i.e. second-order epistasis) led to an average improvement (ΔSpearman of 0.04 to 0.19) over training on doubles with low levels of epistatic content. The improvement in model performance can be explained by at least three mechanisms. First, the models are more strongly absorbing mean epistatic effects per mutation; consistent with this, training on higher-epistasis doubles is accompanied by larger coefficient shifts (Fig. S3A-D). Second, although the training set sizes are equal between conditions, sampling from higher-epistasis bins redistributes observations among mutations (Supplementary Table 2); for example, GB1 D266G appears in 18-21 training doubles in the 80-100 bin versus 5-7 in the 0-20 bin. This may reduce prediction error variance disproportionately for mutations that matter most for multimutant prediction. Third, it is possible that sampling from higher-epistasis bins selects mutations that are observed at a higher frequency in the test set. In general, the average fraction of test-set multimutants containing each training-double mutation (Supplementary Table 3) was similar across bins for most proteins (e.g. GB1, 5.0% in all bins), but decreased at higher-epistasis bins for Phototropin (48.7% to 34.0%) and IGPD (5.0% to 3.9%), and increased only for scFv (0.8% to 1.1%). Overall, we infer the first two mechanisms contribute. An increased proportion of epistatic content in the double mutant training data improves both the Ridge and FCNN models, through coefficient shifts caused by mean epistatic effect absorption as well as improved estimation of prediction-relevant coefficients (i.e. mutations that are more informative for multimutant prediction). Visani et al.’s Appendix B attributes the improvement from adding doubles to prediction error variance reduction under a strictly additive null (Visani et al. 2026). Our stratified-sampling design holds training set size fixed and matches single-mutant effect magnitudes, isolating the contribution of the epistatic composition of the training doubles.

### 2.2. Comparing Ridge and FCNN models for multimutant extrapolation

Visani et al. concluded that MULTI-evolve’s FCNN does not outperform Ridge models in terms of test set prediction performance in our high N benchmarking across 12 previously published DMS datasets (see their Fig. 4) (Tran et al. 2026; Visani et al. 2026; Notin et al. 2023; Li et al. 2023; Engelhart et al. 2022; Johnston et al. 2024; Thomas et al. 2025). Indeed, we did not perform this comparison in our original paper. Here, we compared the FCNN and Ridge models on benchmarking datasets with high and low N regimes to determine whether the models were comparable across different proteins and training set sizes. We define high N as training on all the single and double mutants present in the original DMS datasets, whereas we define low N as training on a fraction of those mutants (≤300 variants or ≤10% of the original singles and doubles training set).

For the high N setting, the datasets were split such that the training set contained single and double mutants, whereas the test set contained variants with three or more mutations (Fig. 3A). To compare the two models, we computed the percent difference in Spearman correlation relative to Ridge, defined as (*ρ*_FCNN_ – *ρ*_Ridge_) / *ρ*_Ridge_ × 100%. We stratified the evaluations based on the mutational load of the test set to also determine if model extrapolation varies based on the mutational load (Fig. 3B-M). Consistent with Visani et al.’s Fig. 4, we do not observe dominance of either model, on average, across the DMS benchmarking proteins, but the conclusion that FCNN does not outperform Ridge is based on aggregate metrics (Visani et al. 2026). By stratifying performance per protein and by the mutational load of the test set, we find that while both models performed similarly for multiple proteins such as AAV2 VP1, NucB, and avGFP (Fig. 3B,E,J), aggregate metrics mask protein- and mutational load-dependent differences in some multimutant prediction. For example, Ridge models were slightly more favorable for the Phototropin dataset (1-4%) (Fig. 3G), whereas FCNN models led to better performance on the GB1 dataset (20-30%) (Fig. 3C). In other cases, performance varies based on the mutational load of the test set variants (e.g. TrpB and ParD3) (Fig. 3F, H).

**Fig. 3.**
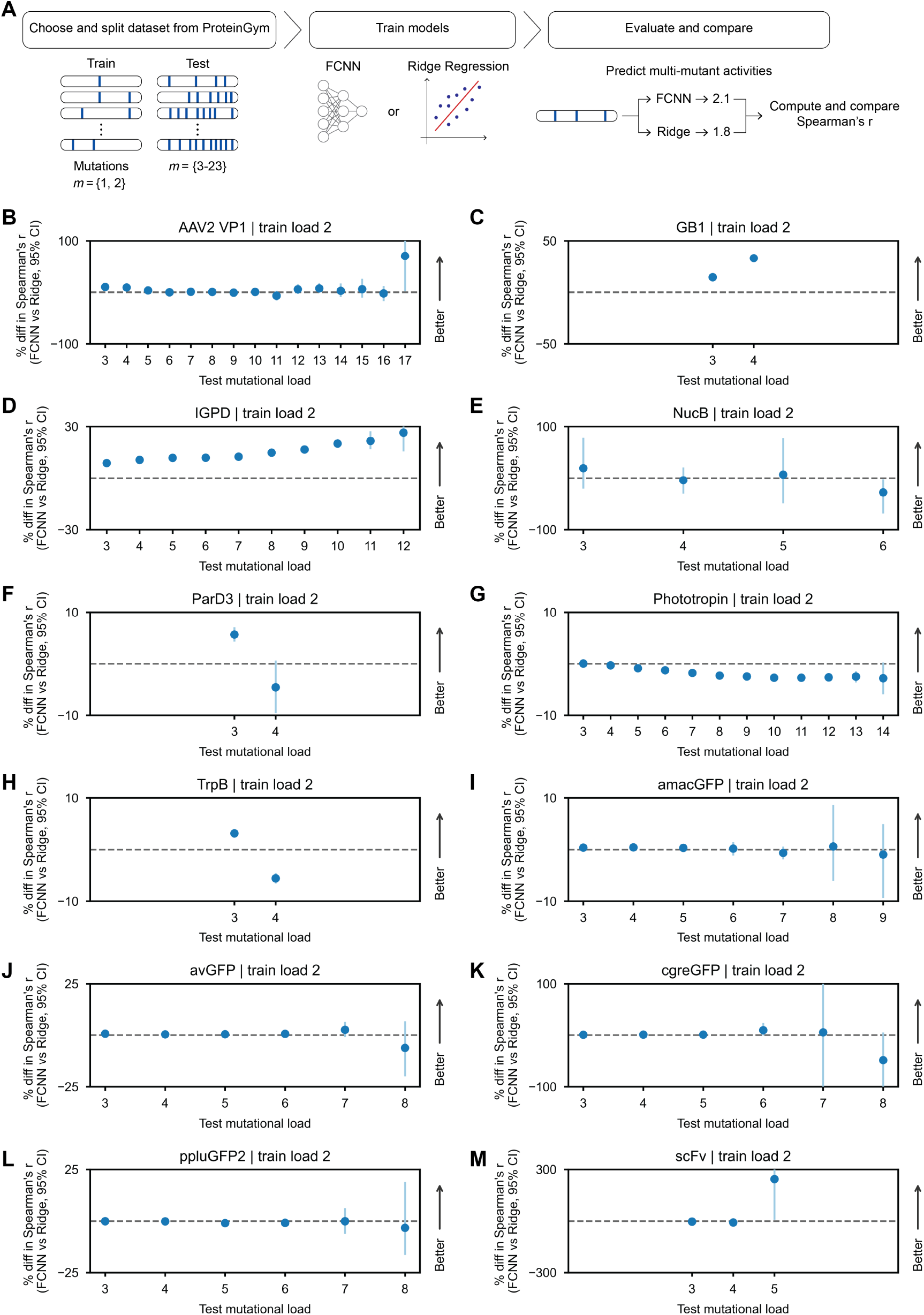
High N benchmarking of models for multimutant extrapolation. (A) Workflow for training and evaluating models for multimutant activity prediction. Models were trained on variants with 1-2 mutations, with sequences one-hot encoded. (B-M) Relative performance of the fully connected neural network (FCNN) versus ridge regression (Ridge) model, reported as the percent difference in Spearman’s *ρ*. Error bars are 95% confidence intervals from paired bootstrap resampling of the shared test set (10,000 iterations).

**Fig. 4.**
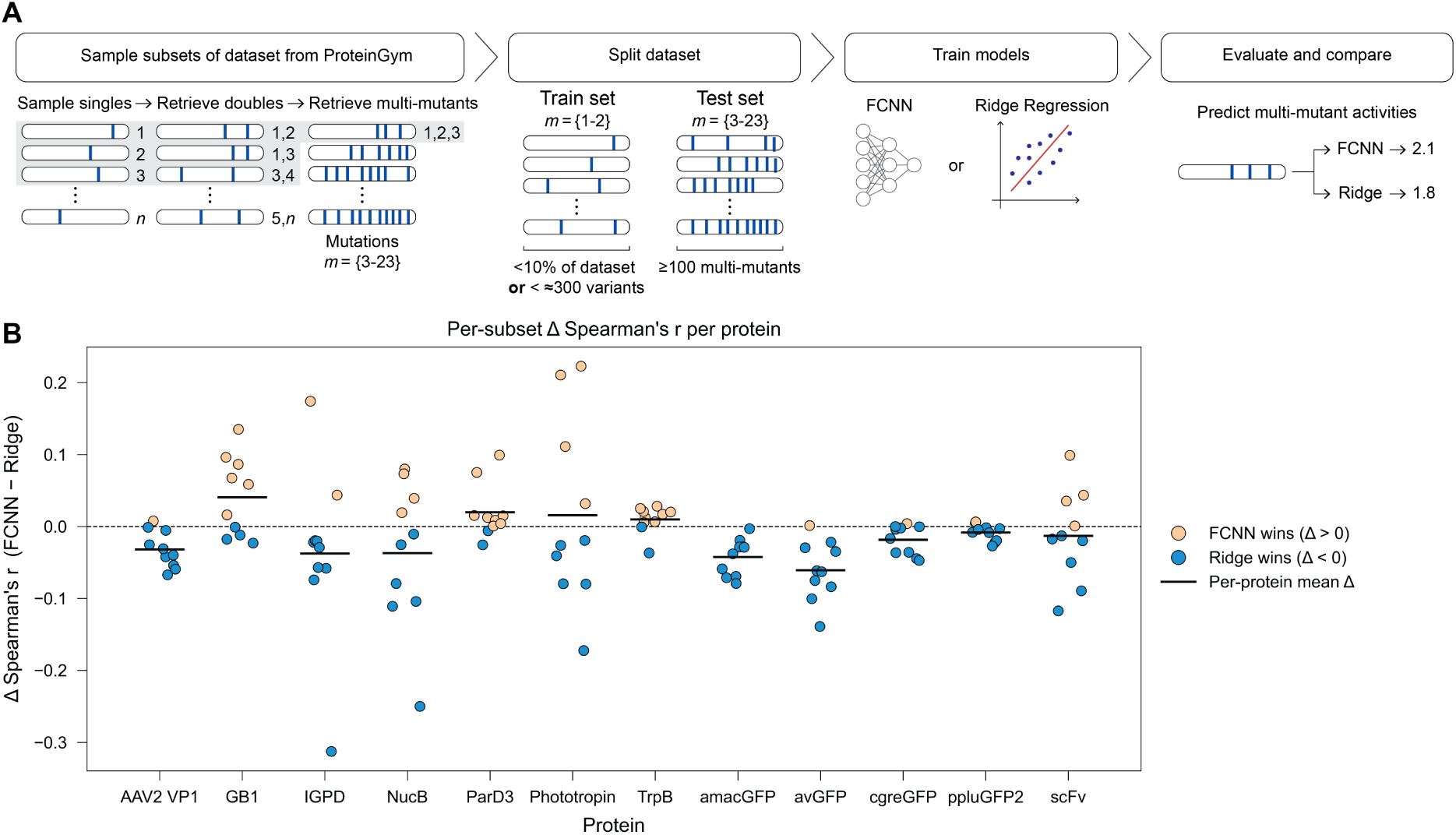
Low N benchmarking of models for multimutant extrapolation. (A) Workflow for training and evaluating models under a reduced training set regime, in which less than 10% of single and double mutants (or fewer than 300 variants) were sampled for training. Sampling was performed such that the test set had at least 100 multimutants. Models used one-hot sequence encodings. (B) Per-subset difference in Spearman’s *ρ* between fully connected neural network (FCNN) and ridge regression (Ridge) model for each protein. Each dot is one sampled data subset; orange indicates FCNN > Ridge and blue indicates Ridge > FCNN.

In the high N regime, both models had access to all available singles and doubles for training. However, model behavior can change substantially with training set size. FCNNs are more prone to overfitting with limited data, whereas Ridge’s linear inductive bias may be advantageous when few examples are available (Hsu et al. 2022; Didi et al. 2026). To evaluate whether the comparability we observed in the high N regime holds under data-limited conditions, we performed low N benchmarking, where we reduced the training set size for each protein. As in the original MULTI-evolve study, for each protein we sampled 10 unique data subsets. In each subset, we first sampled a set of single mutants and then included all available doubles and multimutants composed of those singles; singles and doubles formed the training set, and multimutants formed the test set (Fig. 4A) (Tran et al. 2026). This ensures that every multimutant’s constituent singles appear in training, since one-hot encoding-based models cannot predict variants with unseen singles. We required each test set to contain at least 100 multimutants, which in practice meant training sets contained at most 300 singles and doubles, or 10% of available singles and doubles (e.g. if there were 1000 single and double mutants, 100 or fewer were sampled) (Fig. 4A). We calculated Spearman’s *ρ* on the test set for each data subset and plotted the difference between this value for the FCNN and Ridge models (Fig. 4B). As in the high N regime, models performed comparably in most cases, and for the few observed differences, the optimal model varied in a protein-dependent manner or stochastically across data subsets. Given that GB1 displayed several data subsets where the model performance of FCNN was greater than Ridge, we investigated whether this was a product of learning epistasis. However, we found that improved model performance via an FCNN could not be attributed to learning epistasis, as the predicted epistasis residuals did not correlate with the measured epistasis residuals for the double mutants (Fig. S4A-C). In addition, improved model performance could not be attributed to differences in coefficient shifts (Fig. S5A-B). Our results from both the high N and low N benchmarking establish that the optimal model choice varies based on the protein, training set of mutations, and the extrapolation distance, and for these benchmarking tasks, any improvement over a Ridge model with an FCNN cannot be explained by learning epistasis.

### 2.3. Using pair-wise features to model epistasis

In the benchmarking above, both Ridge and FCNN used one-hot encodings, which, as we have demonstrated, are incapable of directly learning epistasis for our training regimes. To test whether FCNN or Ridge can learn epistasis under modified data encodings, we applied a simple modification, where we provide terms for each unique pairwise mutation in the one-hot encoding. We refer to this encoding as a pair-wise encoding, described in previous studies (Otwinowski and Plotkin 2014; Tresnak and Hackel 2023). First, to evaluate if a pair-wise encoding enables direct learning of epistasis, we generated synthetic protein datasets (see Methods) with 20 single mutants, the set of all double mutant combinations (approximately 190), and 500 multimutants derived from the list of the 20 single mutations (Fig. 5A). The multimutants range from 3 to 7 mutations, with 100 variants per mutational load. For each dataset, we applied epistasis to the double mutants such that the distribution of epistasis residuals matches a Gaussian distribution, and we applied Gaussian noise to the activities of all variants. For multimutant activities, the higher-order behavior in these datasets is fully determined by the singles and the previously drawn pairwise residuals; in other words, the ground-truth model is a pure singles-plus-pairs (second-order) activity function.

**Fig. 5.**
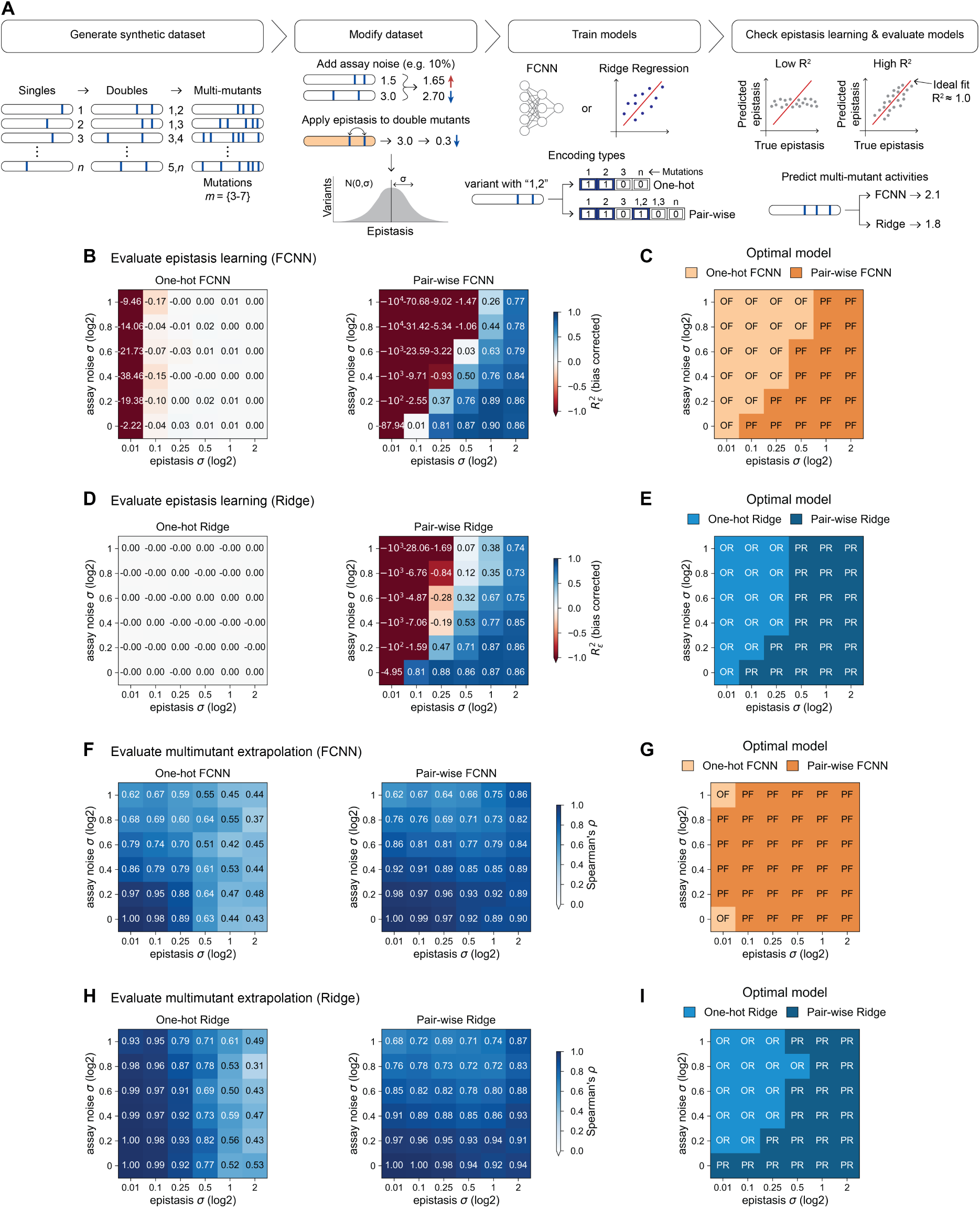
Evaluating different models using synthetic datasets for the ability to learn epistasis. (A) Workflow for generating synthetic datasets to compare models, including fully connected neural networks (FCNN) and ridge regression (Ridge), and sequence encodings (one-hot vs pair-wise) for epistasis learning and multimutant activity prediction. Datasets were generated from single-mutant effects, pairwise epistatic effects sampled at varying standard deviation (*σ*), and assay noise added at varying *σ*. (B) Bias-corrected R^2^ between predicted and true (pre-noise) per-double epistasis residuals (*ε*) when using two encodings with an FCNN model. Each cell is the average across 4 replicate simulations. (C) For the FCNN model, shows which encoding achieves the highest bias-corrected R^2^ at each (epistasis *σ*, noise *σ*) condition. (D) As in (B), but for the Ridge model. (E) As in (C), but for the Ridge model. (F) Spearman’s *ρ* between predicted and true (pre-noise) activity on a held-out test set of multimutants (3–7 mutations), where true activity is the sum of single-mutant effects plus all pairwise epistatic effects. Each cell is the average across 4 replicate simulations. Data is shown from simulations with the FCNN model. (G) For the FCNN model, shows which encoding achieves the highest Spearman’s *ρ* at each (epistasis *σ*, noise *σ*) condition. (H) As in (F), but for the Ridge model. (I) As in (G), but for the Ridge model.

We evaluated the ability of the models to learn epistasis across a range of assay noise levels and epistasis distributions. For epistasis distributions, we increased the standard deviation of the Gaussian distribution applied to the double mutant epistasis residuals (Fig. 5A). We quantified the amount of epistasis learned by any model as a bias-corrected R^2^ (see Methods) between the true epistasis residuals (pre-noise) and the model-predicted epistasis residuals (Fig. 5B-E). Across all conditions, one-hot encoding-based models do not learn epistasis (bias-corrected R^2^ < 0.03). Under conditions without assay noise, pair-wise encoding-based models correctly learn epistasis for low to high levels of epistasis (epistasis *σ* > 0.1; bias-corrected R^2^ of 0.81 to 0.90). In the presence of assay noise, pair-wise encoding-based models learn epistasis correctly only for higher levels of true epistasis (epistasis *σ* > 0.25). These results translate to multimutant activity prediction, where pair-wise encoding-based models perform better than one-hot encoding models when epistasis levels are high (epistasis *σ* > 0.25) (Fig. 5F-I). Our benchmarking with synthetic datasets demonstrates which conditions are required for pair-wise encoding-based models to learn epistasis and improve over a one-hot encoding baseline.

Given these findings, we next asked whether epistasis learned by pair-wise encoding-based models on real experimental data could improve multimutant extrapolation for the DMS datasets we previously benchmarked. We evaluated these models on the same epistatic benchmarking task in Fig. 2, where we trained on increasing amounts of epistatic content (Fig. 6A) and evaluated which real-world datasets enabled learning of epistasis by these models (Fig. S6). The pair-wise encoding improved epistasis learning in most epistatic bins for IGPD and avGFP, and for Phototropin, the pair-wise encoding improved epistasis learning for specific training sets (Fig. S6). For example, compared to one-hot encodings, training on high epistasis bins (80th to 100th percentile) with the pair-wise encoding improved epistasis learning for IGPD, avGFP, and Phototropin (Fig. S6) as quantified with the bias-corrected R^2^ between the measured epistasis residuals and the model-predicted epistasis residuals (Pair-wise FCNN: 0.27-0.50; one-hot FCNN: -0.10-0.11; pair-wise Ridge: 0.01-0.17; one-hot Ridge: 0.0 by construction; see Methods 4.2). However, this did not consistently result in improved multimutant prediction when comparing the pair-wise vs. one-hot FCNN results (avGFP: 0.70 vs. 0.79; IGPD: 0.28 vs. 0.32; Phototropin: 0.29 vs 0.27, respectively) (Fig. 6B). We also did not observe a consistent trend when comparing the pair-wise vs. one-hot Ridge results (avGFP: 0.75 vs. 0.82; IGPD: 0.38 vs. 0.40; Phototropin: 0.52 vs. 0.09, respectively) (Fig. 6B). For Phototropin with a Ridge model, the pair-wise encoding did improve model performance, but this could not be attributed to improved epistasis learning by the pair-wise encoding (R^2^ = 0.01).

**Fig. 6.**
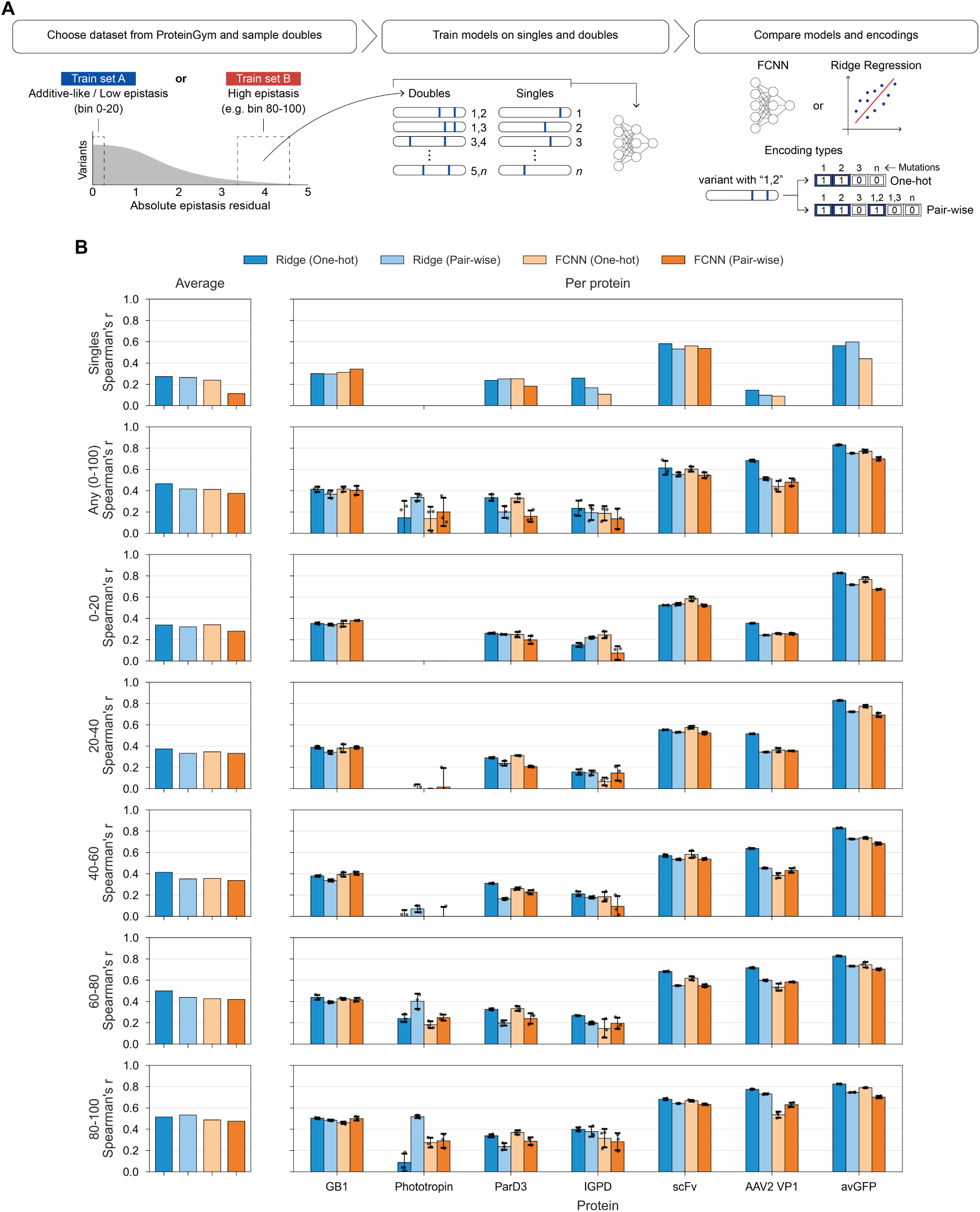
Comparing different models for multimutant extrapolation. (A) Workflow for evaluating multimutant activity prediction. Models were trained on all single mutants plus double mutants stratified-sampled from bins of increasing epistasis (absolute epistasis residual). Doubles from the lowest bin (0–20 percentile) are referred to as additive-like. Models encoded sequences using one-hot or pair-wise encodings. (B) Spearman’s *ρ* across models, encodings, and proteins, stratified by the epistasis percentile of training doubles. Left: average across 7 proteins. Right: per-protein values (3 replicates each). For the Singles condition, since doubles are not sampled, there is only 1 training replicate.

In some cases, despite the protein exhibiting higher epistasis, the pair-wise encoding did not improve model performance over one-hot encodings. While we do observe higher epistasis levels for scFv, AAV2 VP1, and GB1 (epistasis *σ* from 0.7 to 1.9; Fig. S2), which suggests that the pair-wise encoding should help improve model performance, there was not a concordant increase in model performance when the pair-wise encoding enabled epistasis learning. Of these three proteins, the pair-wise encoding consistently improved epistasis learning the most for scFv on epistatic bins between the 20th and 80th percentile. Although the pair-wise encoding only slightly improved epistasis learning over a one-hot encoding for these scFv training conditions (R^2^ 0.10-0.13 vs 0.0, respectively) (Fig. S6), any increase in epistasis learning co-occurred with a decrease in model performance (Fig. 6B). We infer that pairwise interactions may not explain the higher-order epistatic behavior in these datasets, which may exhibit complex higher-order interactions (Buda et al. 2023; Moulana et al. 2022; Sailer and Harms 2017). Overall, for the training regimes and datasets we tested, one-hot encodings are competitive with pair-wise encodings, and adding explicit pairwise interaction terms does not consistently improve multimutant prediction.

This does not rule out the utility of modeling epistasis in multimutant extrapolation. Alternative architectures that explicitly separate singleton from higher-order effects could benefit from modeling higher-order interactions, such as through explicit epistatic terms at different neural network layers, implicit representations that control interaction order, or regularization that promotes sparsity in the higher-order epistatic spectrum (Sethi and Zhou 2024; Aghazadeh et al. 2021). Our results indicate that epistatic information in the training data is itself valuable: training on singles plus doubles outperformed training on singles alone for most proteins and encodings, with the largest gains for training sets enriched in epistatic doubles (Fig. 7), independent of whether epistasis was explicitly modeled. This supports the central premise of MULTI-evolve, in which compact training sets that include double mutants enable accurate multimutant prediction and rapid directed evolution without requiring large datasets.

**Fig. 7.**
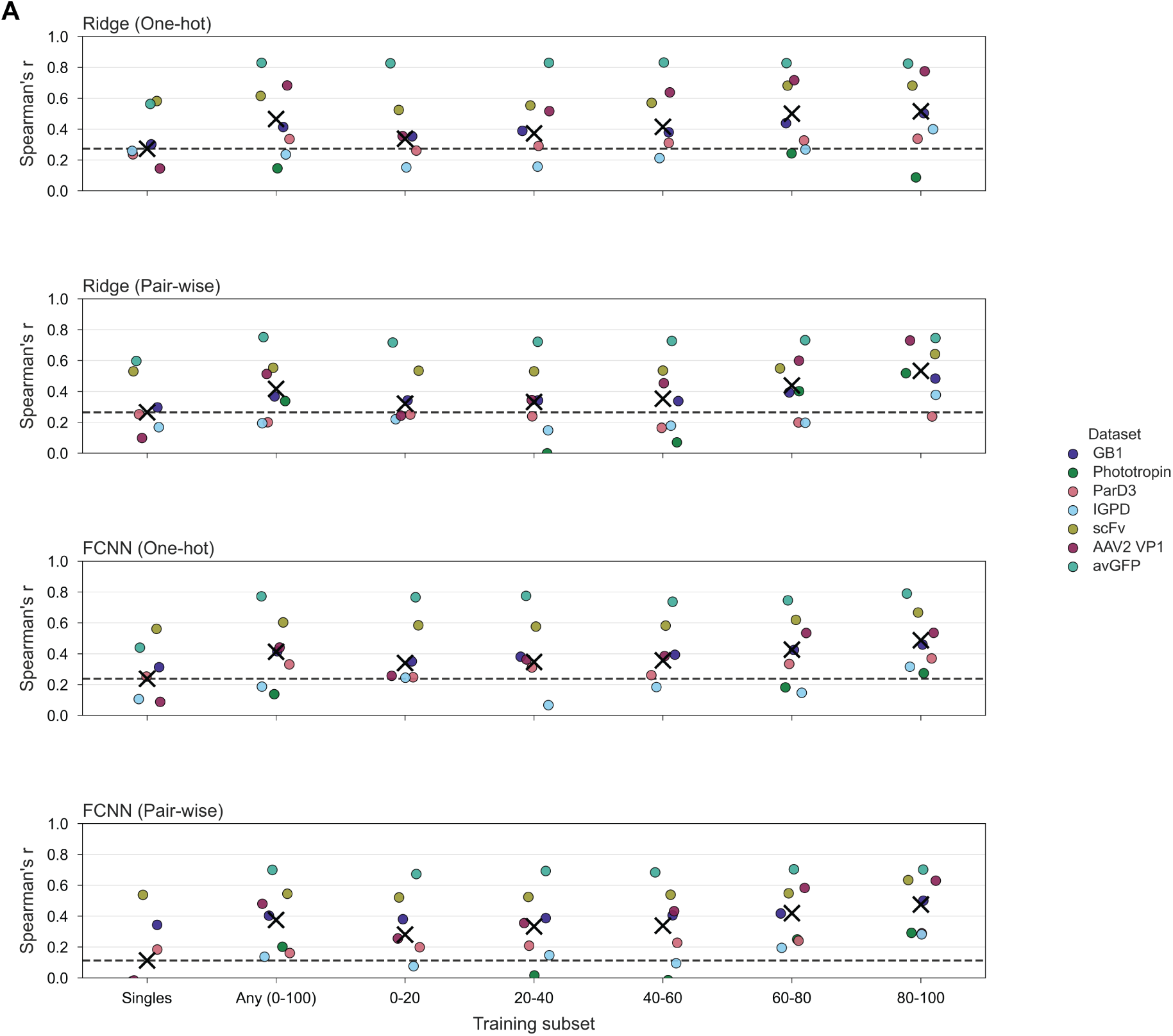
Models trained on singles and doubles are improved relative to models trained on singles alone for multimutant extrapolation. Spearman’s *ρ* across models, encodings, and proteins, stratified by the epistasis percentile of training doubles. Each point represents one protein (mean of 3 replicates). Each subplot represents one model, and for each model, a black dashed line is drawn at the average model performance when trained on single mutants.

## 3. Discussion

Given the points raised in Visani et al., we performed a set of benchmarking experiments to compare FCNN and Ridge models for extrapolating to multimutants. In our original characterization of MULTI-evolve, we benchmarked FCNN models for their ability to predict multimutant activity under high N and low N training regimes, comparing against common baselines including alignment-based models, PLM-based zero-shot predictors, inverse folding models, and few-shot learning approaches, but we did not compare to a linear model (Tran et al. 2026). We performed the same benchmarking tasks to compare the FCNN to Ridge models, and, in agreement with Visani et al., we found that the models perform comparably (Visani et al. 2026). In addition, we observed that the optimal model can depend on the protein, the mutational load of the test set, and the set of training mutations (Fig. 3, 4, and Fig. S4).

Although the models are comparable in performance, our benchmarking continues to support an influence of epistatic information on model behavior. We find that increasing the epistatic content in the training dataset improves model performance for both the FCNN and Ridge models (Fig. 2). This comparison was performed with training set size held fixed between training sets with higher epistatic content and those drawn from the additive-like or low-epistasis (lowest 20%) regime, and with single-mutant effect magnitudes matched across conditions. Holding training set size fixed partially controls for prediction error variance reduction, which reduces noise in each coefficient, although the mutations sampled differ between conditions and could lead to improved estimation of the coefficients most relevant for multimutant prediction (Supplementary Table 2). Increasing epistatic content is also accompanied by greater shifts in the mutations’ coefficients, where the shifts can arise from coefficient-level bias absorption of mean epistatic effects as well as from prediction error variance reduction (Fig. S3) (Otwinowski and Plotkin 2014; Visani et al. 2026). If the shifts are entirely attributable to variance reduction, this would be consistent with Visani et al.’s conclusion that additive models suffice to explain MULTI-evolve’s performance (Visani et al. 2026). To the extent that the shifts reflect absorbed mean epistatic effects, the models instead learn an additive projection of the epistatic landscape, through which epistatic information in the training data influences model output. Regardless of the relative contributions of bias absorption and variance reduction to the coefficient shifts, the epistatic composition of the double mutants, not only their number, affects multimutant prediction at fixed training set size. Double-mutant training sets that capture epistatic interactions are therefore more informative for extrapolation than additive-like ones, supporting MULTI-evolve’s emphasis on leveraging epistatic information captured in double mutants.

We demonstrate that alternative pair-wise encoding-based models show the potential to learn pairwise epistasis through benchmarking on synthetic datasets. The overall predictive performance of pair-wise encoding-based models relative to the simpler one-hot encoding method depends on the ratio of epistatic signal to assay noise (Fig. 5). However, this direct epistasis learning did not consistently translate to improved model performance on real DMS data (Fig. 6, Fig. S6). These results suggest that, at least for the encoding strategies tested, one-hot models trained on singles and doubles, without explicit epistatic terms, can be comparably effective for multimutant extrapolation from real experimental data. In most cases, the inclusion of double mutants in the training data – the core experimental strategy of MULTI-evolve – improved the accuracy of multimutant prediction (Fig. 7).

Higher-order multimutant behavior could demand learning more than pairwise epistasis. Across our benchmarking tasks, models were limited to training on single and double mutants, and therefore, our findings are limited to these training regimes and proteins evaluated. To enable models to effectively learn higher-order epistatic interactions, they must be supplied with either richer inductive priors or more data. From this perspective, we believe that expansions along both axes – incorporating inductive priors to the model such as epistatic regularization developed in EpistaticNet, or expanding dataset generation and model training to extensive triple and quadruple mutants – will improve the model’s higher-order epistatic modeling capabilities and ability to generalize (Aghazadeh et al. 2021). Nevertheless, our results show that the modeling strategy presented in the original MULTI-evolve study is reliable for multimutant design. MULTI-evolve’s FCNN-mediated multimutant extrapolation draws on the information contained in the training doubles, including their epistatic composition, rather than on explicitly learned epistatic interactions. We agree with Visani et al. that machine learning-guided methods should compare to common baselines to be precise about such claims. The experimental components of MULTI-evolve, such as PLM ensemble-based single-mutation nomination, MULTI-assembly for rapid multimutant synthesis, and the integrated workflow that enables single-round MLDE, remain a highly effective pipeline for the design and construction of optimized multimutants for protein engineering.

## 4. Methods

### 4.1. Model training for APEX, dCasRx, and huABC2

Models were trained as previously described (Tran et al. 2026; Gelman et al. 2021; Freschlin et al. 2024). All models were trained using early stopping with a patience of 15 epochs and a minimum delta (the minimum amount by which the loss must decrease) of 0.00001. We employed the Adam optimizer and mean squared error loss function, allowing a maximum of 300 training epochs. We used the best neural network architectures from the prior work, which were selected from a hyperparameter grid search discussed in the previous study (Tran et al. 2026).

For APEX, the neural network used a hidden layer size of 100, 2 hidden layers, 1e-3 learning rate, and batch size of 32. For dCasRx, the neural network used a hidden layer size of 100, 1 hidden layer, 1e-3 learning rate, and batch size of 4. For huABC2 expression data, the neural network used a hidden layer size of 100, 2 hidden layers, 1e-4 learning rate, and batch size of 16. For huABC2 affinity data, the neural network used a hidden layer size of 100, 1 hidden layer, 1e-4 learning rate, and batch size of 4. *β*_predicted_ was computed as the predicted single mutant activity, while *β*_measured_ was the measured single mutant activity. Both FCNN and ridge models were trained using 10-fold cross-validation, where 1 fold was reserved for testing and the remaining variants were partitioned into training and validation, where 15% was allocated to the validation set. For the ridge model, the regularization coefficient (values tested were [0.1, 1, 10, 100]) was chosen based on the best mean Spearman correlation of the validation set, averaged over the 10 folds. Single mutant predicted activities were averaged across the ensemble of 10 folds. For comparing the concordance in multimutant prediction between FCNN and ridge models (Fig. S1), models were trained on raw fold-change activity values using 10-fold cross-validation, as in the original study. Activities were averaged across an ensemble of 10 folds.

### 4.2. Computation of epistasis residuals and stratified sampling of epistasis data subsets

For each protein dataset, we partitioned variants by mutation count into singles (one substitution), doubles (two substitutions), and higher-order multimutants (>2 substitutions). DMS activity scores were log10-transformed when the dataset’s native scale was linear and otherwise used as provided (Notin et al. 2023; Li et al. 2023; Engelhart et al. 2022; Johnston et al. 2024; Thomas et al. 2025; Sinai et al. 2021; Somermeyer et al. 2022; Aakre et al. 2015; Sarkisyan et al. 2016; Pokusaeva et al. 2019; Chen et al. 2023; Wu et al. 2016). For each double mutant, we computed an epistasis residual (*ε*), also referred to as the epistatic effect, as the deviation of the double’s measured log-activity (y_ij_) from the additive expectation of its constituent singles (y_i_, y_j_):

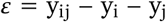

For GFP variants, the additive expectation was instead computed on WT-normalized single effects to account for the multiplicative-on-linear-scale interpretation of brightness measurements (Somermeyer et al. 2022; Sarkisyan et al. 2016):

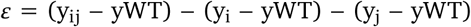

To compute the predicted epistasis residuals, we computed the epistasis residual from a given fold’s activity predictions for the corresponding singles and double mutant, and then averaged the residuals across folds. To quantify how much epistasis a model has “learned”, we used a bias-corrected R^2^, which assesses fit independent of any constant offset between predicted and measured epistasis residuals. Specifically, the mean difference between predicted and measured values is removed from the prediction errors prior to scoring:

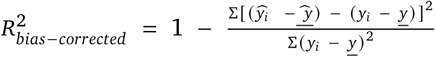

where *ŷ_i_* and *y_i_* represent the predicted and measured epistasis residuals for a given mutant *i*, respectively. And *<u>ŷ</u>* and *<u>y</u>* represent the mean predicted and mean measured epistasis residuals, respectively. By construction, an additive model (e.g. one-hot Ridge) predicts the same epistasis residual for every double mutant (equal to the negative of the intercept), so its bias-corrected R^2^ is exactly zero and serves as a reference point rather than an empirical measurement. Nonlinear models such as the one-hot FCNN are not constrained to constant residuals, so their values are empirical. Because the metric scores agreement in both pattern and amplitude, it penalizes amplitude error as well as poor correlation: predictions with the correct pattern but half the true amplitude score 0.75, and predictions at twice the true amplitude score 0. Intermediate values can therefore reflect either weak recovery of the epistatic pattern or a scale mismatch, and we report Pearson r and regression slope alongside it. When the variance of the measured or true epistasis residuals is small (e.g. epistasis *σ* ≤ 0.1 in the synthetic datasets, or the 0–20 bin in DMS datasets), the denominator approaches zero and small prediction errors yield large negative values.

The doubles were split by sign of the residual, ranked by the absolute value of the residual within each sign, and converted to within-sign percentiles via scipy.stats.rankdata (average ties). Sign-stratified percentiles were then pooled and binned into five 20-percentile-wide epistasis-magnitude bins (0–20, 20–40, 40–60, 60–80, 80–100), where the lowest bin contains the most additive pairs and the highest bin contains the most strongly epistatic pairs (positive or negative).

Because epistasis magnitude is correlated with the magnitudes of the constituent single-mutant effects, naive bin-wise sampling would confound epistasis bin with the size of (|y_i_| + |y_j_|), defined as the single-effect magnitude sum *s*. To remove this confound, we matched the distribution of *s* across bins. We defined matching strata by applying pd.qcut with 10 quantile-based bins to *s* on a reference population (the lowest-epistasis bin, 0–20), yielding stratum edges and a per-stratum reference count n_k_^ref^. The matching range [*s*_min_, *s*_max_] was set from this reference (again, the lowest-epistasis bin, 0–20), and doubles outside the range were excluded from sampling everywhere.

To ensure every epistasis bin can satisfy the same per-stratum target, rather than letting any single bin (e.g. the most-epistatic one) act as the sole anchor, we set the per-stratum target count by the cross-bin minimum. For each stratum k, we counted, in each of the five epistasis bins, the number of in-range doubles available (i.e. doubles that are within [*s*_min_, *s*_max_]), and defined the global stratum target n_k_ as the minimum of (i) the reference count n_k_^ref^ and (ii) the smallest per-bin availability across the five bins. This target n_k_ is deterministic for a given dataset and is shared by every epistasis bin and the random control. Strata in which any bin contains zero in-range doubles receive n_k_ = 0 and are dropped from sampling, so the effective sampling range may shrink inward of [*s*_min_, *s*_max_] even though the nominal bounds are unchanged.

For each of the 3 replicates we drew n_k_ doubles per stratum without replacement from each of the five epistasis bins, so every bin within a replicate matches the same single-effect-magnitude distribution stratum-for-stratum with no within-bin deficit (guaranteed by construction, since n_k_ never exceeds any bin’s available count). Replicates are independent draws sharing only the stratum target counts, not the sampled mutants. As a random-composition control, an additional “random doubles” (i.e. “Any (0-100)” condition) draw per replicate samples n_k_ doubles per stratum uniformly from the full pool of valid in-range doubles.

### 4.3. Model benchmarking on varying epistasis bins

Model benchmarking on varying epistasis bins (Fig. 2,6,7, and Fig. S3, S6) was conducted as previously described (Tran et al. 2026). After setting aside the multimutants (3 or more mutations) into the test set, the remaining variants were split via 5-fold cross-validation to perform hyperparameter optimization for each dataset. The best hyperparameters were chosen based on the Spearman correlation on the validation set, averaged across the five folds. For the neural network hyperparameter grid search, hidden layer size was fixed at 100, the number of layers searched was [1,2,3,4,5], the learning rates included [1e-2, 1e-3, 1e-4], and the batch sizes included [16,32,64,128]. All neural network models were trained using early stopping with a patience of 15 epochs and a minimum delta (the minimum amount by which the loss must decrease) of 0.00001. We employed the Adam optimizer and mean squared error loss function, allowing a maximum of 500 training epochs. For the ridge models, we tested regularization coefficients [0.1, 1, 10, 100]. We trained models using a one-hot encoding and a pair-wise encoding. To compute the metrics in Fig. S3, we used the single mutants that come from the training doubles of the respective epistasis data subset being compared to the additive-like (0-20) bin.

For the pair-wise encoding, each variant was represented as a sparse binary vector over a training and validation set-derived basis comprising the set *S* of all single substitutions observed in training and validation set variants of mutational load ≤ 2 and the set *P* of all unordered substitution pairs co-occurring in any training and validation set double mutant (pair keys in canonical sorted order). For a variant carrying *k* substitutions, the first |*S*| entries flag its constituent singles and the remaining |*P*| entries flag all C(k, 2) co-occurring pairs that appear in *P*, with substitutions or pairs absent from the basis dropped at encoding time. The basis is rebuilt per train/test partition, so higher-order variants are projected onto a singles-and-pairs representation estimable from the training split alone.

### 4.4. Model benchmarking in Figure 3 and 4

Model benchmarking for multimutant extrapolation (Fig. 3-4, and Fig. S4) was conducted as previously described (Tran et al. 2026; Gelman et al. 2021; Freschlin et al. 2024). For neural network models, training was unchanged. To train ridge models, we tested regularization coefficients [0.1, 1, 10, 100], and the regularization coefficient was chosen based on the best mean Spearman correlation of the validation set, averaged over the 5 folds.

For the high N benchmarking experiments, one protocol detail to clarify is that Visani et al.’s DMS comparison (their Fig. 4) evaluates Ridge on held-out triples plus ≥4-mutation variants, while our published Table S3, from the original MULTI-evolve study, reports performance on ≥4-mutation variants only (Tran et al. 2026; Visani et al. 2026). This discrepancy does not affect the qualitative conclusions that the FCNN and Ridge perform comparably on these benchmarks, but it may account for small differences between our reported values and theirs.

### 4.5. Evaluating models using synthetic datasets

Each synthetic dataset was built on a wild-type “protein” defined as a length-100 alanine homopolymer, so every non-WT substitution at any position was a valid mutation. We drew 20 random mutations. The 20 sampled single mutants were assigned activities by taking 20 fold-change values evenly spaced on the interval from 1.0 to 3.0 and applying a log base 2 transform. After the singles were defined, we enumerated all 190 possible double mutants (20 choose 2). In some cases, the single mutations covered the same position, so as a result, this may lead to less than 190 double mutants. For the double mutants, we assigned each one a baseline activity equal to the additive sum of its two constituent single-mutant log2 effects. We then injected pairwise epistasis on doubles by adding an independent Gaussian residual with mean epi_mean_ and standard deviation epi_stdev_ to each double’s log2 activity; a residual of magnitude *r* therefore corresponds to a 2*^r^*-fold shift in linear-scale activity.

Multimutant variants were generated by splitting a budget of 500 variants evenly across mutational loads *k* = 3, 4, 5, 6, and 7, yielding 100 variants per load. For each variant of load *k* we sampled *k* of the 20 singles uniformly without replacement, rejecting any draw that duplicated an already-emitted variant. The clean log2 activity for each multimutant was set to the sum of its *k* single-mutant log2 effects plus the sum of the pairwise epistasis residuals across all *k*-choose-2 constituent pairs, where the pair residual for any pair was the residual that had already been drawn for the corresponding double mutant. No additional Gaussian epistasis was applied at the multimutant stage, so the higher-order behavior in these datasets is fully determined by the singles and the previously drawn pairwise residuals; in other words, the ground-truth model is a pure singles-plus-pairs (second-order) activity function.

After the clean log2 activities had been assigned, an observed assay readout was produced by adding independent Gaussian noise with mean 0 and standard deviation noise_stdev_ to every non-wild-type row. The wild-type activity was fixed to 0. Because activities are stored in log2 space, additive Gaussian noise on log2 fold-change is the analog of multiplicative log-normal noise on the raw fold-change scale.

We crossed 6 noise levels with 6 epistasis standard deviation levels and generated 4 independent datasets per cell using consecutive seeds drawn from a fixed base seed of 42, yielding 144 datasets in total. Each dataset has an entirely independent draw of single-mutant identities, single-mutant fold-changes (in their fixed sorted order), pairwise epistasis residuals, multimutant compositions, and assay noise.

Models were trained using 5-fold cross-validation. For the ridge models, we tested regularization coefficients [0.1, 1, 10, 100]. For neural network models, we used a fixed architecture of hidden layer size 100, 2 hidden layers, 1e-3 learning rate, and batch size of 8. We trained neural networks as described above.

## 6. Data and code availability

Data and code for reproducing the benchmarking experiments and data analysis are available at github.com/ArcInstitute/MULTI-evolve.

## 7. Acknowledgements

We thank all members of the Hsu lab and Konermann lab for advice and feedback. We thank Brian Plosky, Andreas Puschnik, April Pawluk, and Brian Hie for helpful discussions. We thank Matthew Nemeth and Fangping Wan for reviewing the computational work.

## Supplementary Material

### A. Supplementary figures

**Fig. S1.**
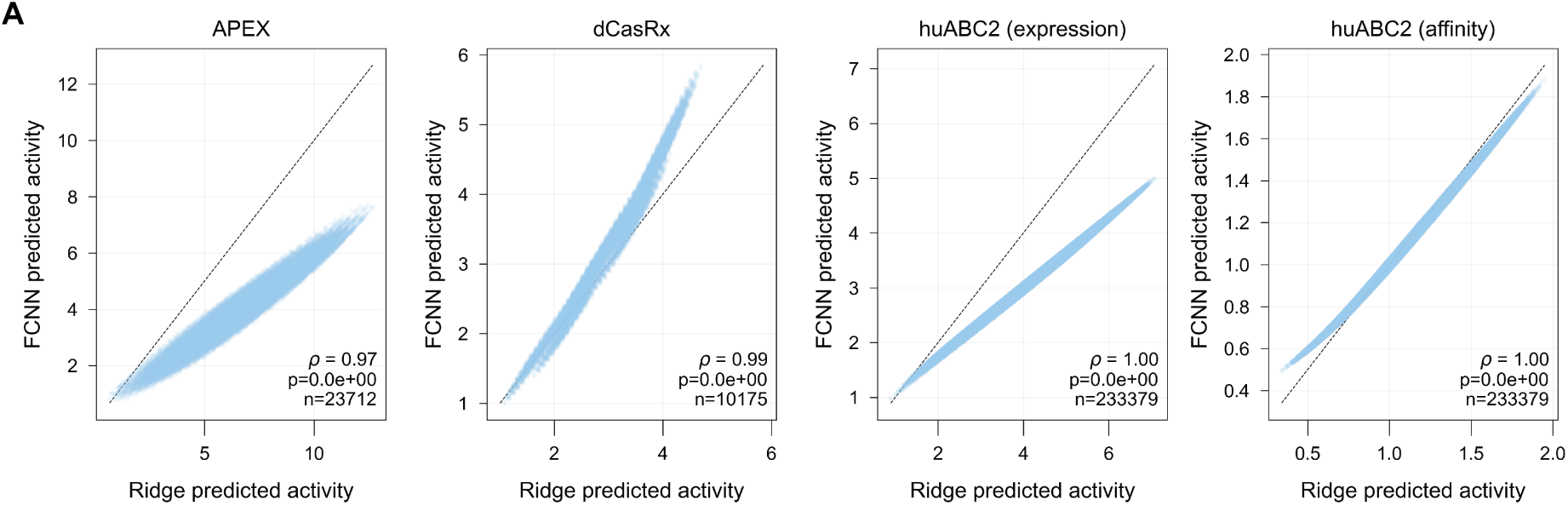
Ridge regression and fully connected neural network (FCNN) models yield concordant fitness predictions for proteins engineered with MULTI-evolve. Scatterplot comparing predicted activities from the FCNN and the ridge regression (Ridge) models for all possible multimutant combinations with 3-10 mutations. Each point is the ensemble-averaged prediction across 10 folds. Models used one-hot sequence encodings. Spearman’s *ρ*, two-sided p-value, and number of variants (n) are inset.

**Fig. S2.**
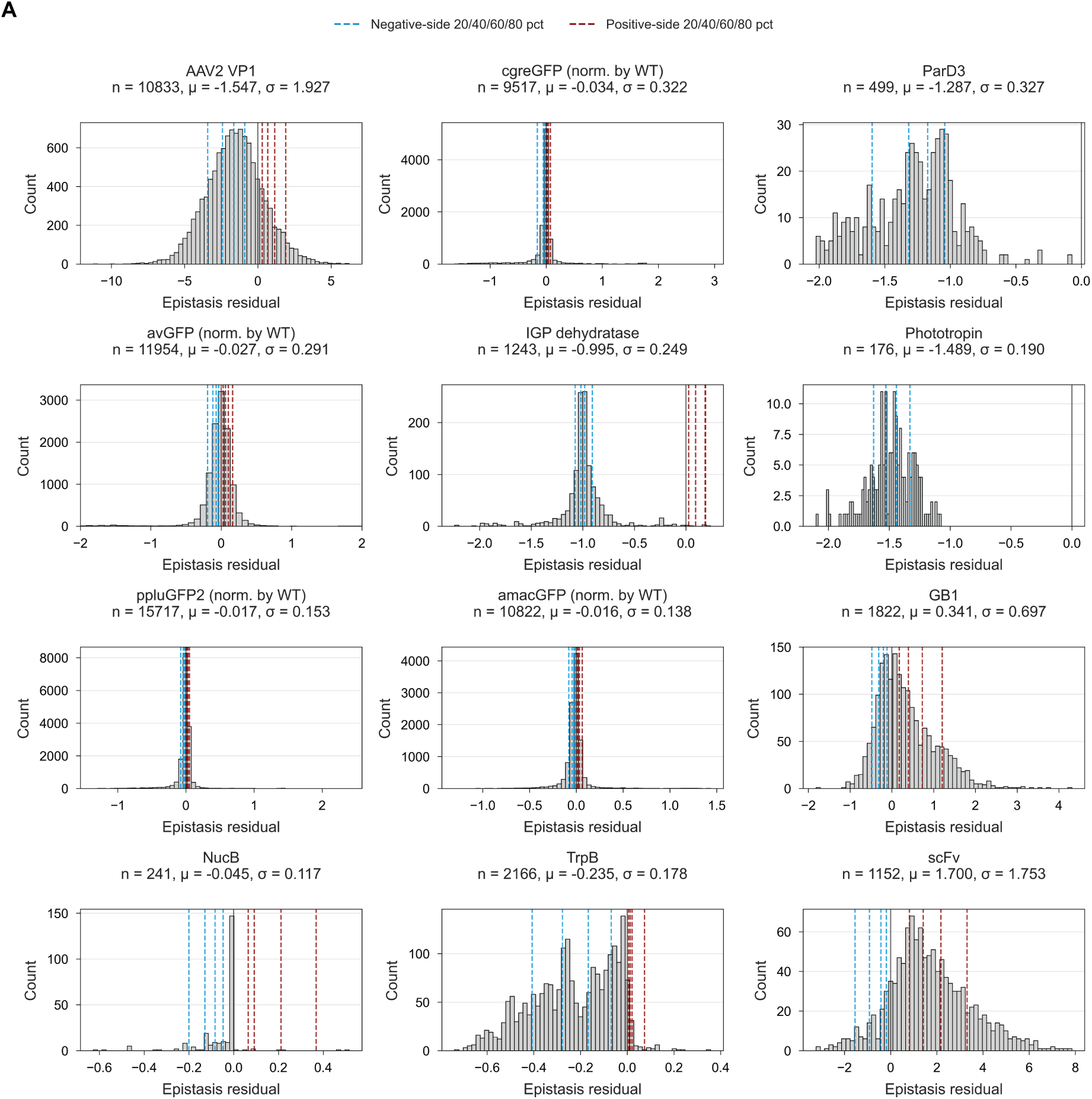
Epistasis residual distributions. Distribution of epistasis residuals, derived from double mutants, for proteins used in the model benchmarking. n represents the number of training doubles.

**Fig. S3.**
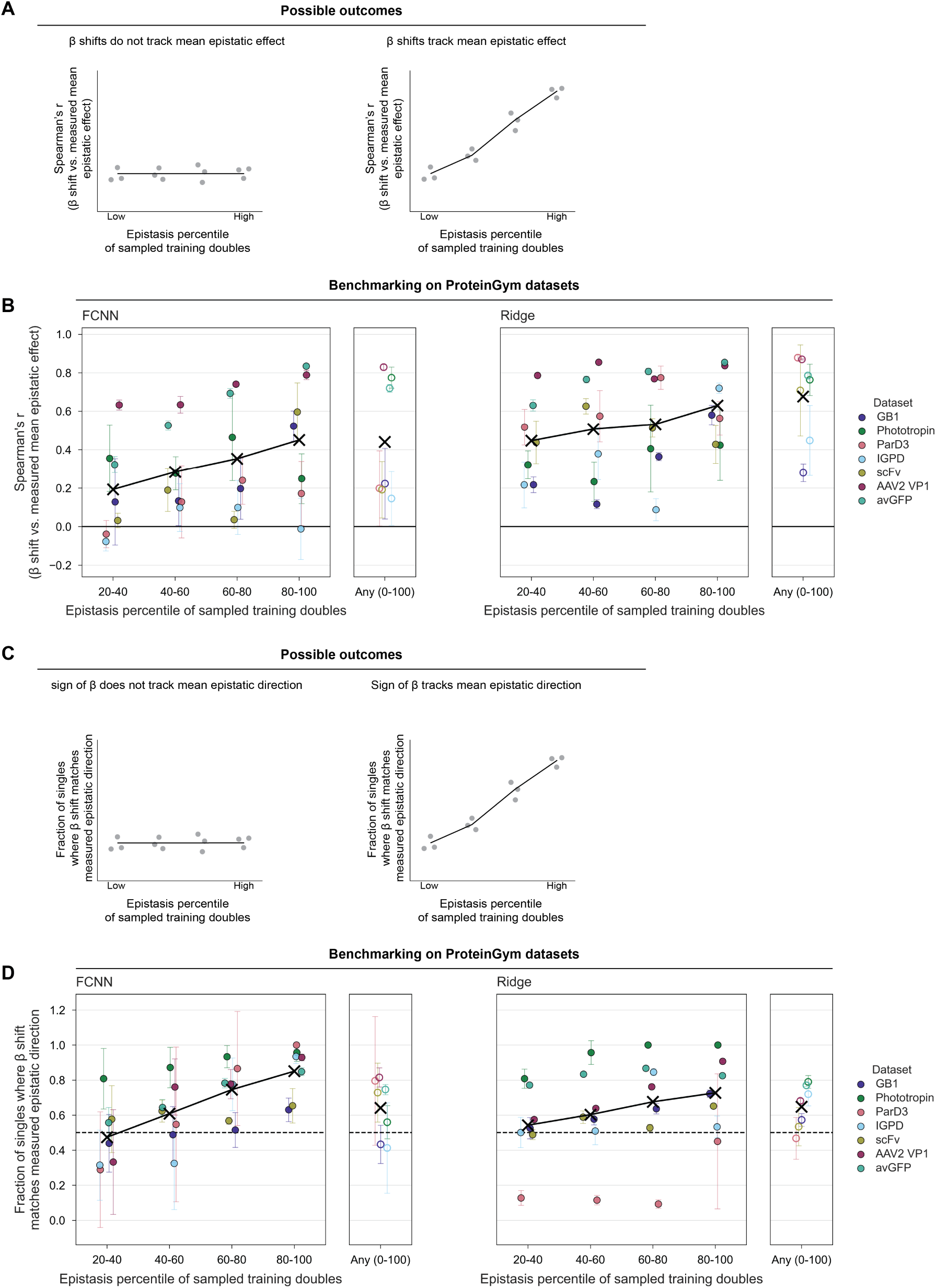
Evaluating the effect of epistatic information on the agreement between single mutant prediction shifts and the measured mean epistatic effect of doubles containing that single. (A-D) Evaluating whether single-mutant coefficient shifts track the mean epistatic effect per mutation for the fully connected neural network (FCNN) and the ridge regression (Ridge) models. Models used one-hot sequence encodings. (A) and (C) represent possible outcomes. (A) Spearman rank correlation between the shift in predicted single-mutant activity (*β* shift) and the measured mean signed epistasis residual of doubles containing that single, as a function of training-double epistasis percentile. *β* shift is defined as the change in predicted activity relative to training on the additive-like (lowest 20%) reference. If coefficient shifts track the mean epistatic effect (through bias absorption, variance reduction, or both), then the correlation between *β* shift and mean epistatic effect should increase with more epistatic content in the training set. (B) As in (A), but using ProteinGym benchmark datasets. Each dot represents the average±std of 9 replicate pairings. (C) Fraction of single mutants for which the sign of *β* shift matches the sign of the measured mean epistasis residual. If coefficient shifts track the mean epistatic direction (through bias absorption, variance reduction, or both), then the sign of the *β* shift should match the mean epistatic direction. The fraction of *β* shift that matches should increase with more epistatic content in the training data. (D) As in (C), but using ProteinGym benchmark datasets. Each dot represents the average±std of 9 replicate pairings.

**Fig. S4.**
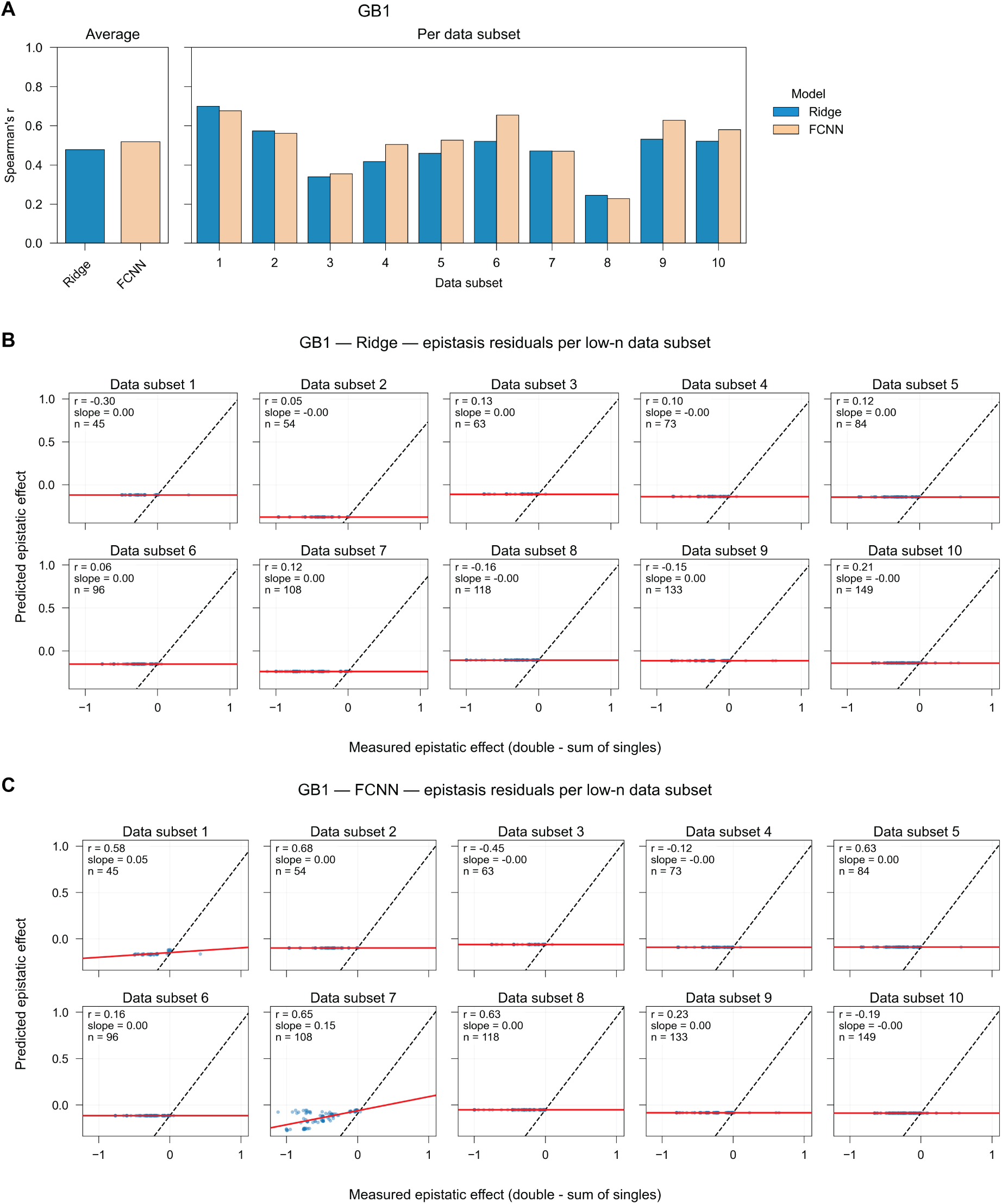
Evaluating whether differences in model performance for low N benchmarking on GB1 are related to a difference in epistasis learning. (A) Per-subset Spearman’s *ρ* for ridge regression (Ridge) and fully connected neural network (FCNN) models on GB1 across the 10 sampled training subsets, with the average shown at left. Models used one-hot sequence encodings. (B-C) Measured versus model-predicted per-double epistasis residuals across the 10 GB1 subsets, for Ridge (B) and FCNN (C). Predicted residuals are averaged across an ensemble of 5 folds. The red line is an ordinary least-squares fit; the inset reports the Pearson correlation r, the slope of the regression line, and the number of double mutants n. If the slope of the regression line begins to align with the slope of the “y=x” black dotted line, then the model is learning epistasis as the model’s predictions of epistasis scale appropriately with the measured epistatic effect.

**Fig. S5.**
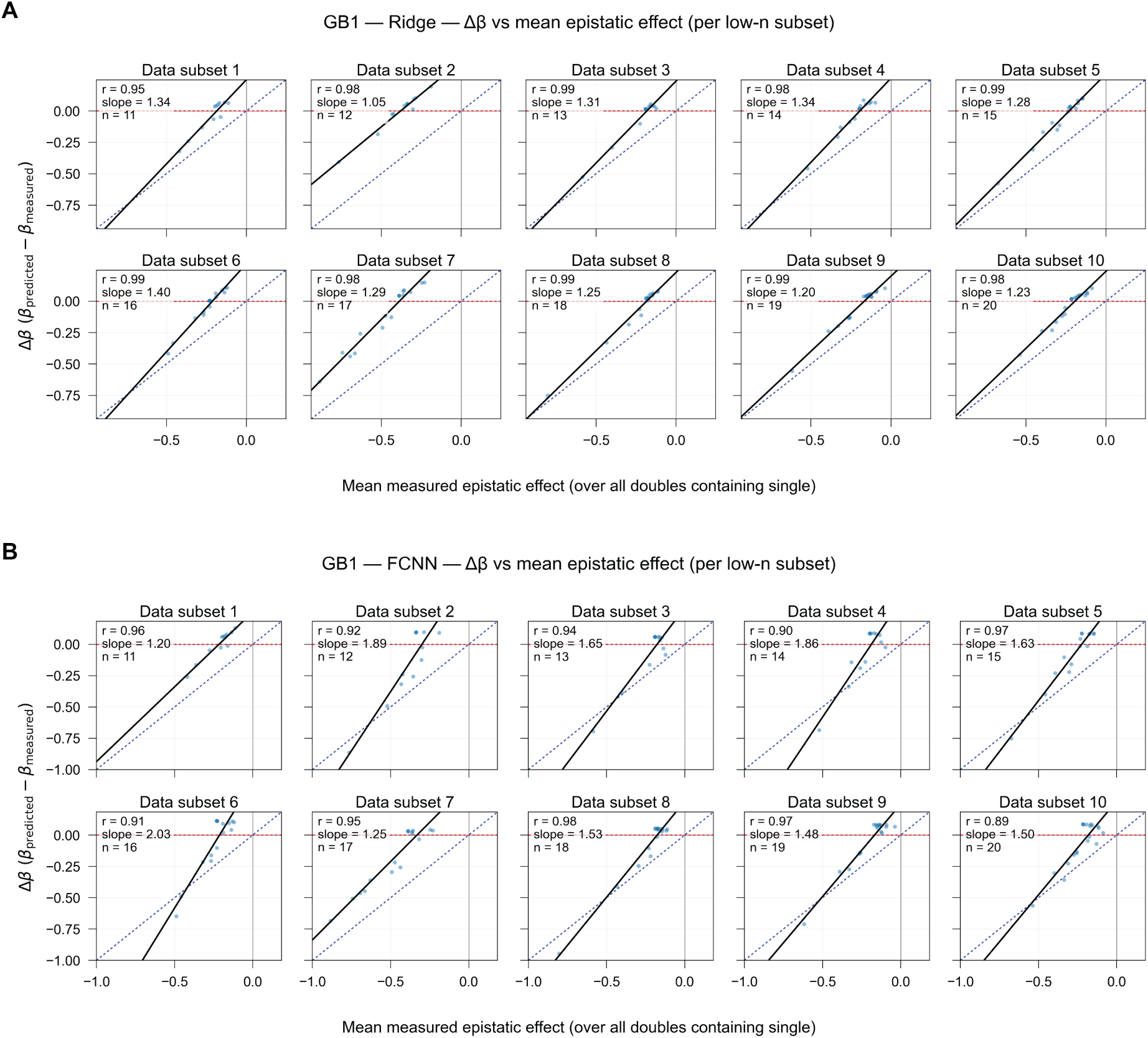
Evaluating whether differences in model performance for low N benchmarking on GB1 are related to differences in model coefficient shifts. (A) For each single mutant, the shift in its model-inferred coefficient (Δ*β* = *β*_predicted_ – *β*_measured_) is plotted against its measured mean epistatic effect, defined as the mean epistasis residual across all double mutants containing that single. The black line is an ordinary least-squares fit; the inset reports the Pearson correlation r, the slope of the regression line, and the number of single mutants n. The red dotted line indicates the expectation if neither epistasis nor variance reduction affects *β*. If the slope of the regression line aligns with the slope of the “y=x” blue dotted line, then epistasis or variance reduction influences *β*. Data are shown for the Ridge model. Models used one-hot sequence encodings. (B) As in (A), but using data from FCNN model.

**Fig. S6.**
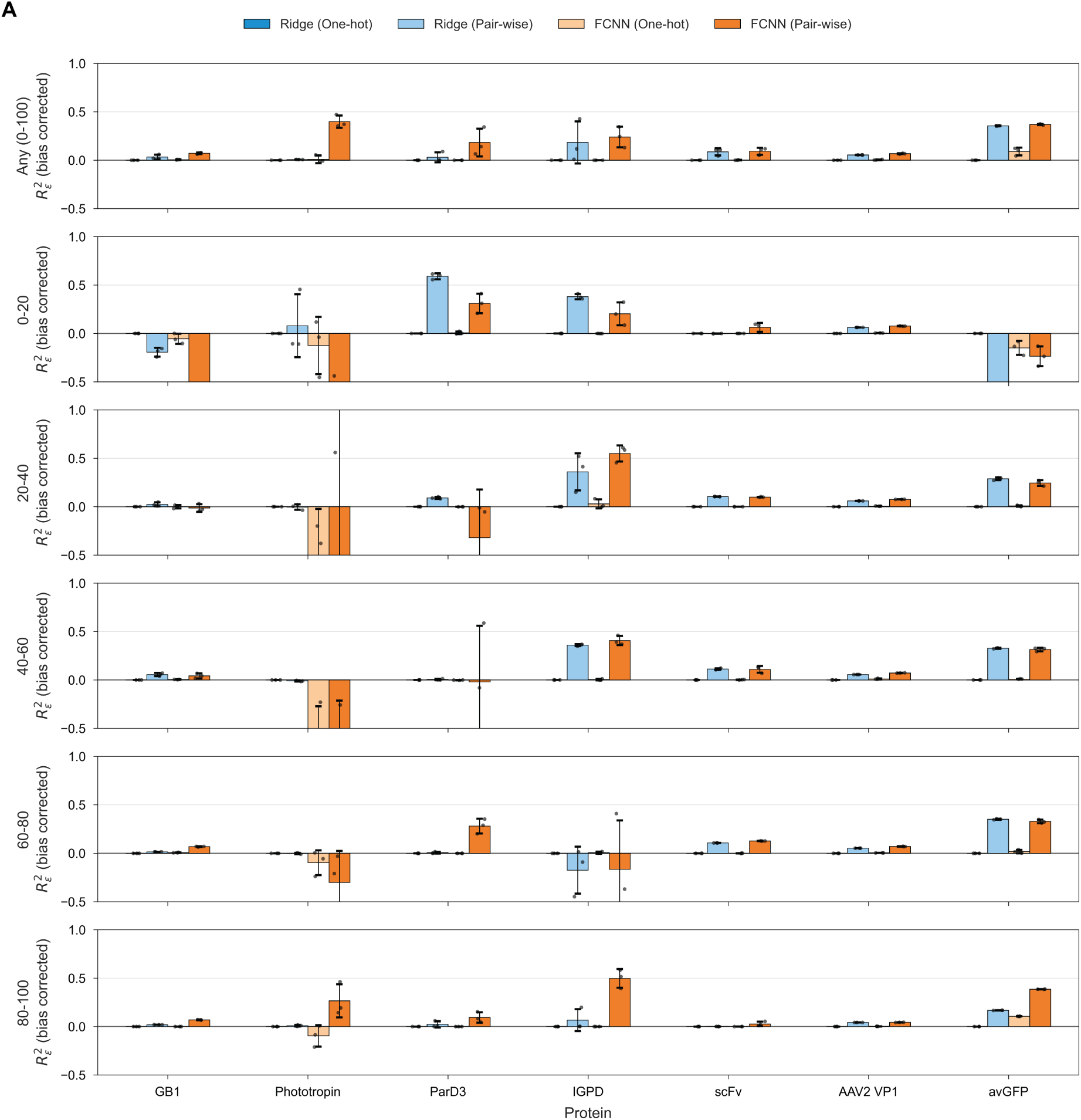
Evaluating the amount of epistasis learned across different models and encodings. Bias-corrected R^2^ between predicted and measured per-double epistasis residuals (*ε*) across models and encodings, per protein, stratified by training-double epistasis percentile. Each bar is the average across 3 replicates.

**Fig. S7.**
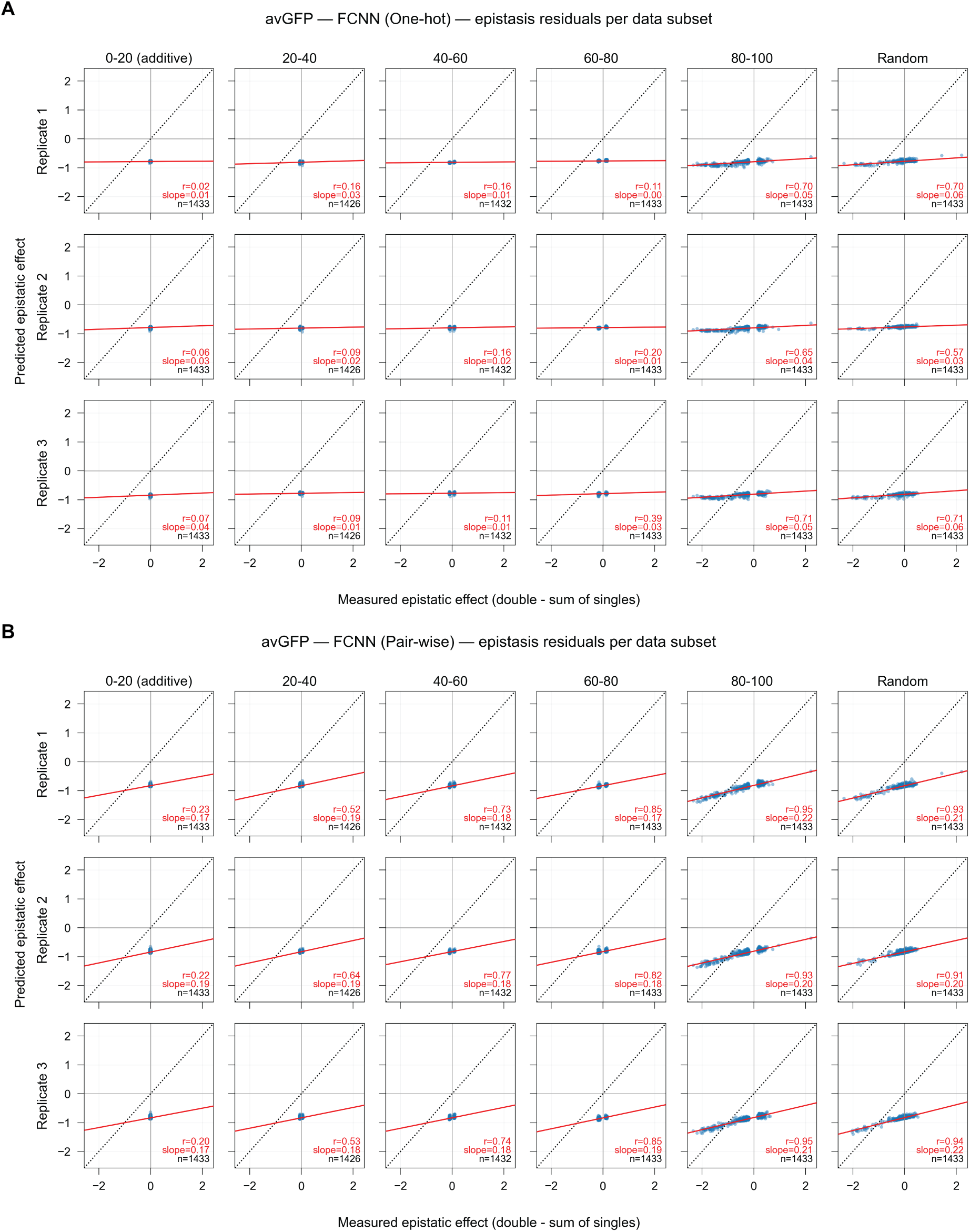
Evaluating epistasis learned for avGFP across different encodings using an FCNN model. (A) Measured versus model-predicted per-double epistasis residuals across the epistasis data subsets and replicates when using a one-hot encoding. The red line is an ordinary least-squares fit; the inset reports the Pearson correlation r, the slope of the regression line, and the number of double mutants n. If the slope of the regression line begins to align with the slope of the “y=x” black dotted line, then the model is learning epistasis as the model’s predictions of epistasis scale appropriately with the measured epistatic effect. (B) As in (A), but using a pair-wise encoding.

**Fig. S8.**
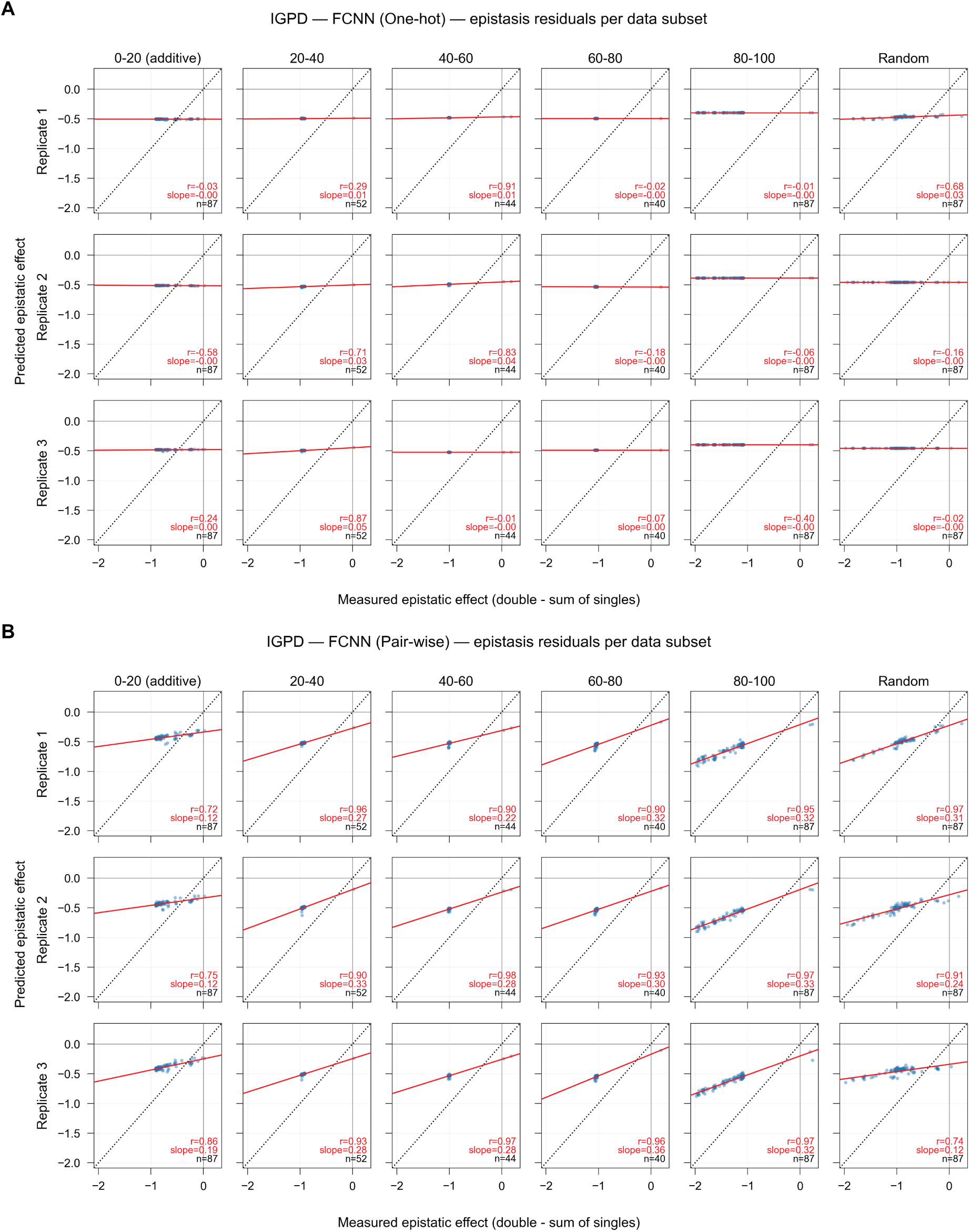
Evaluating epistasis learned for IGPD across different encodings using an FCNN model. (A) Measured versus model-predicted per-double epistasis residuals across the epistasis data subsets and replicates when using a one-hot encoding. The red line is an ordinary least-squares fit; the inset reports the Pearson correlation r, the slope of the regression line, and the number of double mutants n. If the slope of the regression line begins to align with the slope of the “y=x” black dotted line, then the model is learning epistasis as the model’s predictions of epistasis scale appropriately with the measured epistatic effect. (B) As in (A), but using a pair-wise encoding.

**Fig. S9.**
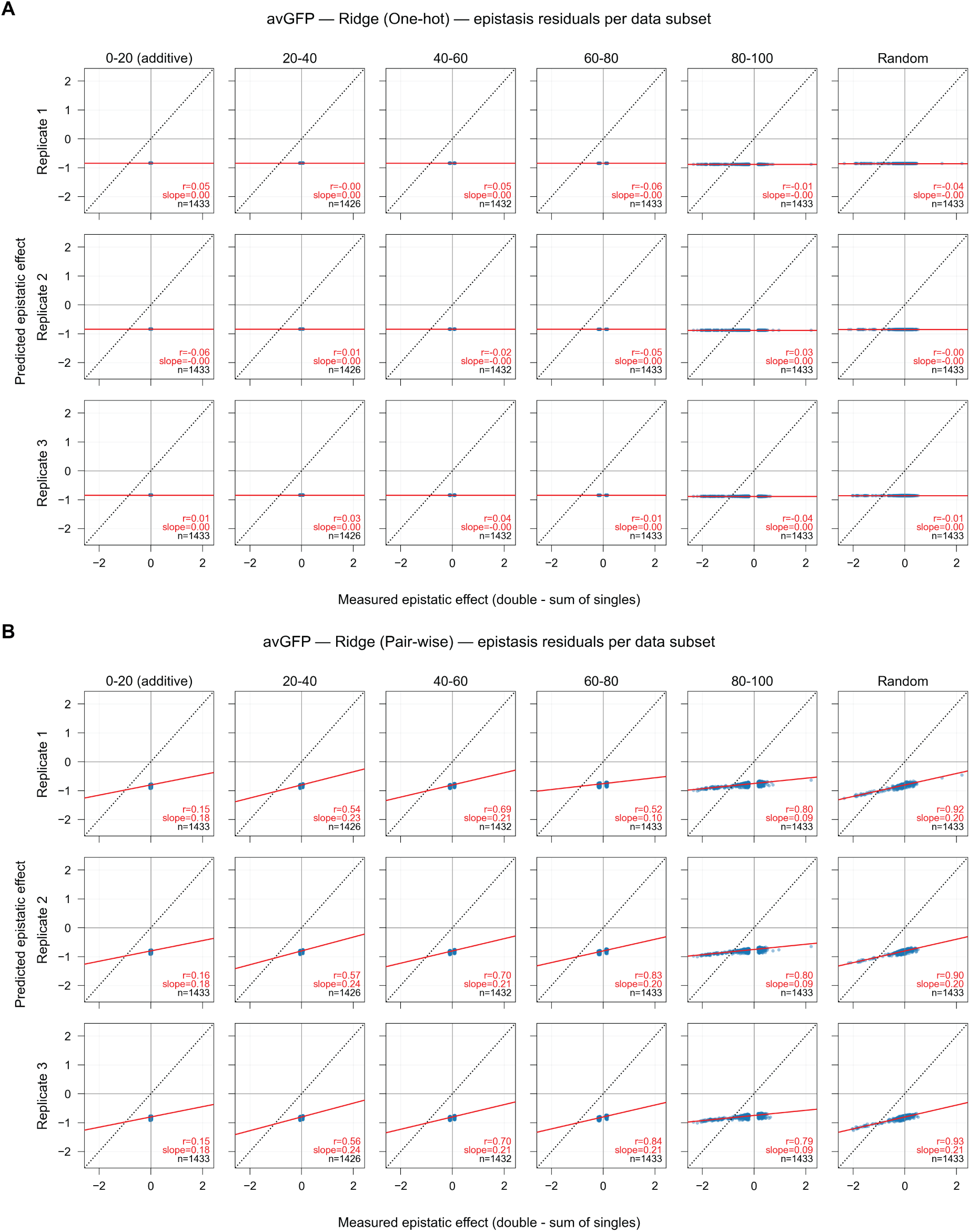
Evaluating epistasis learned for avGFP across different encodings using a Ridge model. (A) Measured versus model-predicted per-double epistasis residuals across the epistasis data subsets and replicates when using a one-hot encoding. The red line is an ordinary least-squares fit; the inset reports the Pearson correlation r, the slope of the regression line, and the number of double mutants n. If the slope of the regression line begins to align with the slope of the “y=x” black dotted line, then the model is learning epistasis as the model’s predictions of epistasis scale appropriately with the measured epistatic effect. (B) As in (A), but using a pair-wise encoding.

**Fig. S10.**
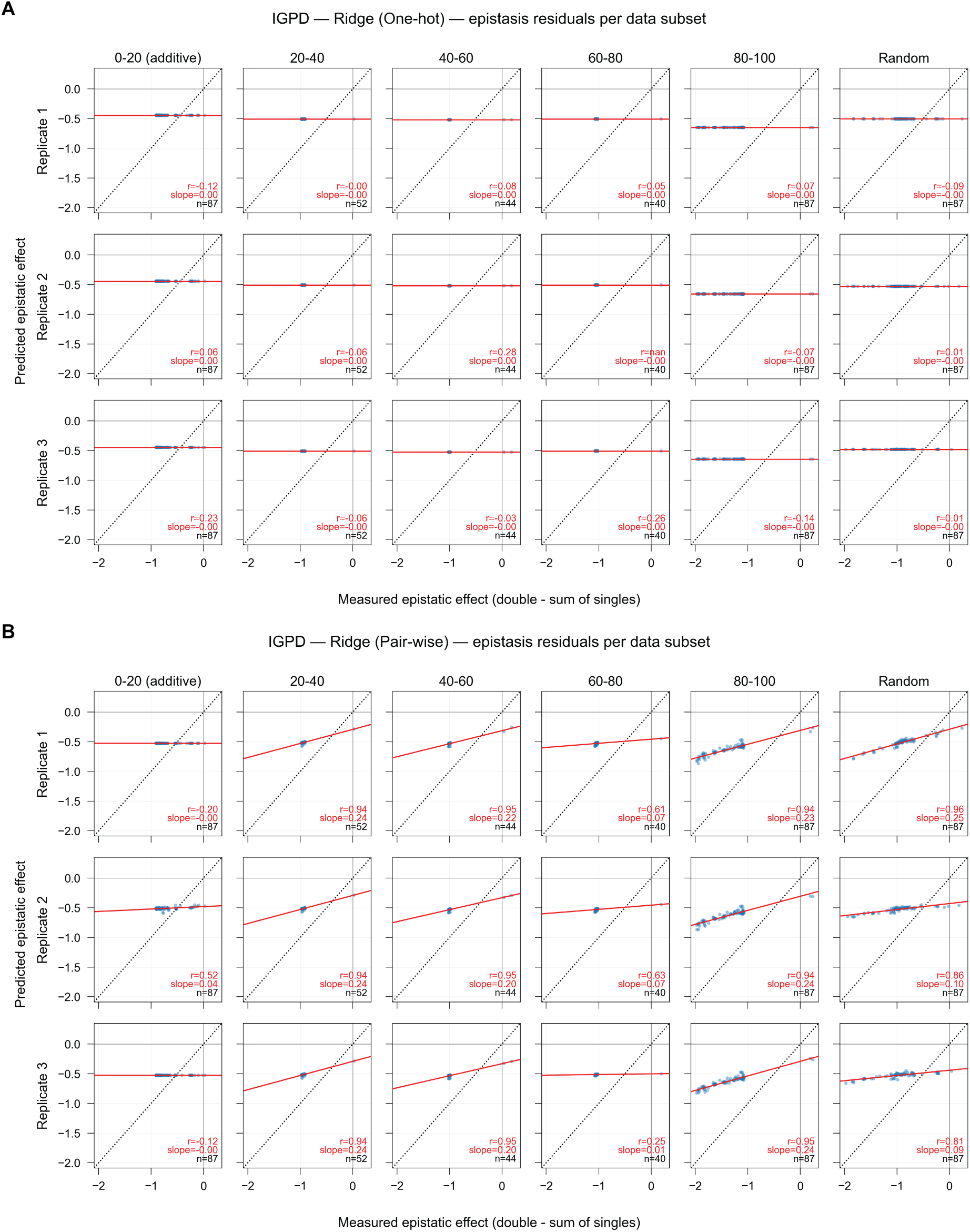
Evaluating epistasis learned for IGPD across different encodings using a Ridge model. (A) Measured versus model-predicted per-double epistasis residuals across the epistasis data subsets and replicates when using a one-hot encoding. The red line is an ordinary least-squares fit; the inset reports the Pearson correlation r, the slope of the regression line, and the number of double mutants n. If the slope of the regression line begins to align with the slope of the “y=x” black dotted line, then the model is learning epistasis as the model’s predictions of epistasis scale appropriately with the measured epistatic effect. (B) As in (A), but using a pair-wise encoding.

### B. Supplementary tables

S1 | **Training set sizes for epistasis-stratified benchmarking.** Number of single and double mutants in the training set for each dataset and condition: singles only (Fig. 7), each epistasis bin (0–20, 20–40, 40–60, 60–80, 80–100), and the random-composition condition (Any (0–100)), for each of 3 replicates. All available single mutants are included in every condition. The number of doubles is fixed across bins and replicates within a dataset, as set by the stratified sampling procedure (Methods 4.2).

S2 | **Number of training double mutants containing each single mutation.** One sheet per dataset. Each row is a single mutation (with its position) and each column is a training subset (epistasis bin and replicate, or random-composition draw). Values are the number of sampled training doubles in which that mutation appears. Because the total number of training doubles is fixed within a dataset, these counts show how observations are redistributed among mutations across epistasis bins, and therefore how the number of observations informing each mutation’s coefficient changes. Only mutations present in at least one sampled double are listed.

S3 | **Representation in the multimutant test set of single mutations contained in training doubles.** One sheet per dataset. Each row is a single mutation and each column is a training subset. Values are the fraction of multimutant test-set variants that contain that mutation, shown only for mutations present in that subset’s training doubles (blank otherwise). The “average” row gives the mean across mutations present in each subset and summarizes how well each subset’s training doubles cover the test set.

## Notes

https://www.github.com/ArcInstitute/MULTI-evolve

### Competing Interest Statement

V.Q.T. and P.D.H. are inventors on a patent submitted by Arc Institute related to this work with provisional patent application number #63/767,201. P.D.H. acknowledges outside interest as a cofounder of Monet AI and Stylus Medicine; a member of the board of directors at Stylus Medicine; a scientific advisory board member at Veda Bio; and a venture partner at Thrive Capital. S.K. has no competing interests to declare.

### Funding

- Arc Research Institute
- Rainwater Charitable Foundation
- Shurl and Kay Curci Foundation

